# Inhibitory Priming Enables Visual Feature Preference in Neural Networks

**DOI:** 10.64898/2026.12.23.776466

**Authors:** Yiwai Chow, John K. Tsotsos

## Abstract

This study investigated whether feature-based priming can shift a visual model’s response toward a target shape when it appears with a distractor in the same scene. Using SparseShape, a biologically motivated model of shape processing in the ventral and dorsal visual pathways, we derived priming weights from the model’s responses to a prime and propagated them from higher to lower layers. We then compared the primed and unprimed responses across 50 two-object scenes, using each object in turn as the prime. We tested four modulation conditions for feature-based priming. The results show that suppression produced the largest mean target-distractor contrast gain (2.67), compared with balanced modulation (1.96) and the two enhancement conditions (both 1.32). Across the model’s layers, larger target-distractor gains occurred where the two objects’ feature responses overlapped less, suggesting that priming works better when the two shapes have more distinct feature representations. While top-down modulation is often implemented through enhancing relevant features, our results show that suppressing less relevant features was more effective than enhancement for separating a primed target from a distractor, consistent with the Selective Tuning model’s design.

## 1. Introduction

Everyday visual scenes often contain many competing objects, yet the human visual system can quickly separate a relevant shape from surrounding distractors. Visual attention helps us do this by biasing processing toward task-relevant information rather than treating all inputs equally (Moran and Desimone, 1985). However, what makes one feature more likely to draw our attention than another?

One mechanism is priming, a process in which prior exposure to a stimulus can influence how subsequent stimuli are processed. For example, if you are shown a sheet of yellow paper before entering a room with an apple and a lemon on the table, the lemon is more likely to draw your attention first because it shares the colour of the prime. This is an example of feature-based priming, where prior exposure to a feature biases attention toward matching objects.

In this paper, we use priming in the same way. We first present an image to our vision model that serves as the prime and provides feature information without specifying the target’s location in the test scene. We then test whether the model’s response favours the primed shape when it appears alongside a distractor.

In the example above, colour is used as the primed feature, whereas our model uses shape features such as edge orientation and curvature. Unlike spatial cueing, which guides attention to a likely target location using spatial information (Posner, 1980), feature-based priming biases processing toward matching features without knowing where the stimulus will appear next.

Throughout this study, we explore the feature priming dimension of the Selective Tuning model of visual attention, and investigate how suppressive weights can influence subsequent processing in hierarchical neural networks. We are interested in how inhibitory priming can create feature preference toward the priming target through dynamic weight modulation.

## 2. Related work

In our method, a prime is used to provide top-down guidance. Top-down prior information can influence which visual features receive priority, and this guidance may come from task information, the surrounding scene, or prior exposure to a stimulus. An early visual search model that uses top-down information is Guided Search 2.0, which combines bottom-up and top-down feature activations into an activation map that guides attention (Wolfe, 1994). Another example is contextual priming, in which Torralba (2003) used scene context to guide expectations about the objects in an image. These approaches describe how guidance can be used, and they raise a separate question about how guidance changes responses to competing features.

Two influential models of attention offer different perspectives on how attention modulates responses during visual processing. Selective Tuning, which inspired our priming method, uses top-down task guidance to suppress irrelevant pathways (Tsotsos, Culhane, Wai, Lai, Davis and Nuflo, 1995). Biased Competition, on the other hand, proposes that attention biases competition between stimulus representations by boosting task-relevant stimuli (Desimone and Duncan, 1995). These approaches motivated a question for feature-based priming about whether target preference is created primarily by reducing responses to less relevant features, or by increasing responses to relevant features, or by both.

Other biologically motivated neural network models have also examined how top-down information influences visual processing (see Tsotsos, 2011, for a more thorough review). One early work is FeatureGate, which uses attentional gates to control the flow of information across a hierarchy of spatial maps. These gates are jointly controlled by bottom-up signals favouring locations with distinct features and top-down signals favouring locations with target features (Cave, 1999). The interaction between bottom-up and top-down information can also influence how much an individual feature stands out in an image. In Hamker’s model (Hamker, 2005), prior knowledge is combined with feedforward responses to the image through population-based inference, making features that match the model’s expectations stand out more. Extending Hamker’s approach, Beuth and Hamker (2015) later combined amplification, normalization, and suppression within a single cortical circuit model.

More recently, Lindsay and Miller (2018) used biological feature-based gain across layers of deep convolutional networks to test how boosting target-tuned units improves visual task performance. They compared enhancing responses to preferred features alone with enhancing preferred features while suppressing less preferred features. However, these models generally start from a predefined target template or category tuning and use it either to enhance target neurons or to combine enhancement and suppression together during modulation. In our method, we derive the feature weights directly from the model’s own response to the prime. We are interested in whether suppressing less relevant features alone can produce a stronger target preference than enhancing relevant features. Using the same feature relevance profile, we directly compare suppression, enhancement, and a combination of both within the same network.

Computational models have also used prior information to alter subsequent visual processing. *Priming Neural Networks* by Rosenfeld, Biparva and Tsotsos (2018) is the closest related priming work. Their model integrates a separate stream for top-down guidance and uses category cues to improve object detection and semantic segmentation. Other deep learning approaches modify intermediate feature responses using information from an additional input (Perez, Strub, de Vries, Dumoulin and Courville, 2018) or from the network’s own responses to the current image (Hu, Shen and Sun, 2018; Woo, Park, Lee and Kweon, 2018). Unlike these deep learning approaches, our method propagates top-down prime-derived weights through a biologically motivated visual hierarchy.

To examine priming, we implemented this method on the SparseShape hierarchical neural network (Mehrani and Tsotsos, 2023). The network exhibits a very strong match to corresponding neural responses. Its connected components are modelled based on computations in the ventral and dorsal visual pathways. All of the components in our primary model are analytically defined, and their connections let us trace the route of modulation and examine the priming effect at each component.

## 3. Methods

Following the classic Posner cueing task (Posner, 1980), a subject is shown a target cue and then the response to a test stimulus is measured. For our priming method, the network is the subject, and the cue is the prime we show, which acts as a feature-constellation cue rather than a spatial cue, and the test stimulus is an image containing the target cue along with a distractor image. We then compared how the model responded to the same two-object scene before and after applying weights derived from a prime, and measured how much its response shifted toward the primed target. Below, we first describe the modified SparseShape model (Section 3.1) and the priming method (Sections 3.2–3.3), and then present the testing and evaluation setup in Section 4.1.

### 3.1. SparseShape

SparseShape is modelled after the ventral and dorsal pathways of primate visual processing (Mehrani and Tsotsos, 2023). The base model incorporates earlier work on recurrent border ownership (Mehrani and Tsotsos, 2021) and end-stopping and curvature computations (Rodríguez-Sánchez and Tsotsos, 2012). Responses from connected cells contribute to the responses of subsequent layers. Figure 1 shows how the model combines the ventral and dorsal stream outputs to produce the pooled curvature response (referred to as combined local curvature in SparseShape). The different cell components and their connections are shown in Figure A.1 in Appendix A. In our implementation, most components have 6 scales and 12 orientations, with 400 × 400 spatial maps in which each pixel corresponds to a receptive-field centre of a neuron. Components such as MT and pooled curvature aggregate orientation responses into 6 scales.

**Figure 1:**
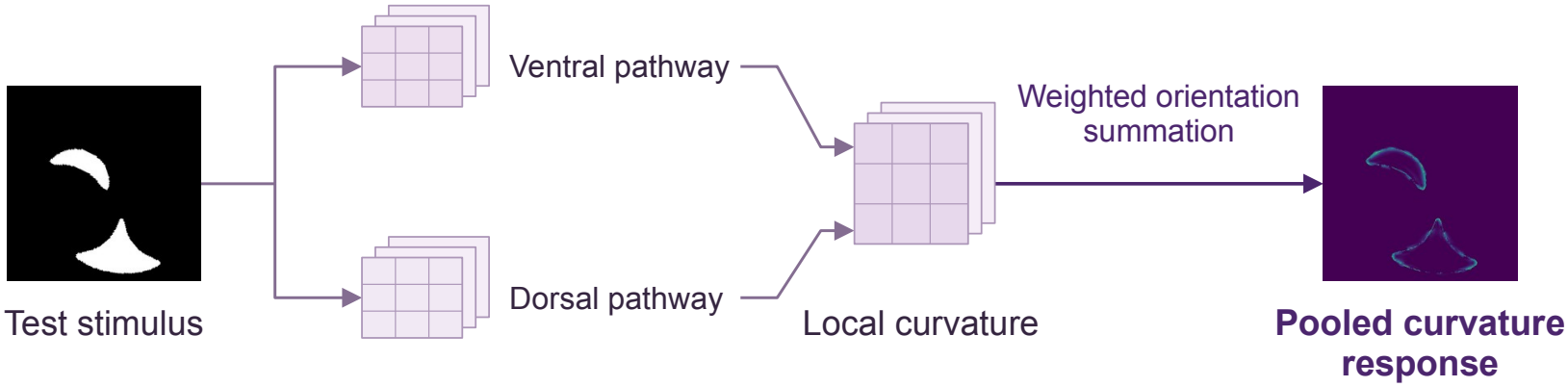
Feature hierarchy of the priming-compatible SparseShape model. Weighted orientation summation combines the local curvature responses to produce the pooled curvature output. The test stimulus and normalized unprimed response are shown for an example two-object scene no. 21 from the 50-scene dataset described in Section 4.1. In this and later response maps, each pixel shows the model’s pooled curvature response at that location in the image, combined across scales and normalized for display. Darker purple shows little or no response, while brighter colours show stronger curvature responses along the object contours. Comparing the brightness on the two objects shows which shape the model favours more strongly.

SparseShape uses analytically defined components between V1 and V2, including simple cells, complex cells, and all the way to local curvature cells. The original SparseShape model includes a learned V4 layer. We do not include it in our primary model, and instead examine its use later in Section 4.3.3. The priming model presented here is purely analytical. These neurons have biological counterparts within the ventral and dorsal streams. For the purpose of this paper, we use the V2 pooled curvature output for evaluation. The V2 output is formed by pooling local curvature responses across all 12 orientations at each of the 6 scales. Each scale has a 400 × 400-pixel response map, and this spatial map structure allows us to measure how much the model’s preference has shifted toward the target.

A key constraint of this priming method, originally described in Tsotsos (1990, Section 4.5), is that we require access to individual cell contributions within a computation. To allow that, we replaced all the max-pooling operations within SparseShape with weighted summation. Max-pooling makes selection decisions in a local data-driven manner, which prevents later global top-down task-driven actions because the global best solution is not always the set of local maxima (Tsotsos, 2011, pp. 46–47). Both the unprimed baseline and the primed condition use this modified architecture. The original max-pooling model is an architectural reference and is not used as the baseline for priming gain. The adaptation retains the feature hierarchy and connections.

### 3.2. Method pipeline

First, we present the prime to the unprimed model and record the feature responses at each component as shown in the lower path of Figure 2. These responses provide the local feature information across the hierarchy.

**Figure 2:**
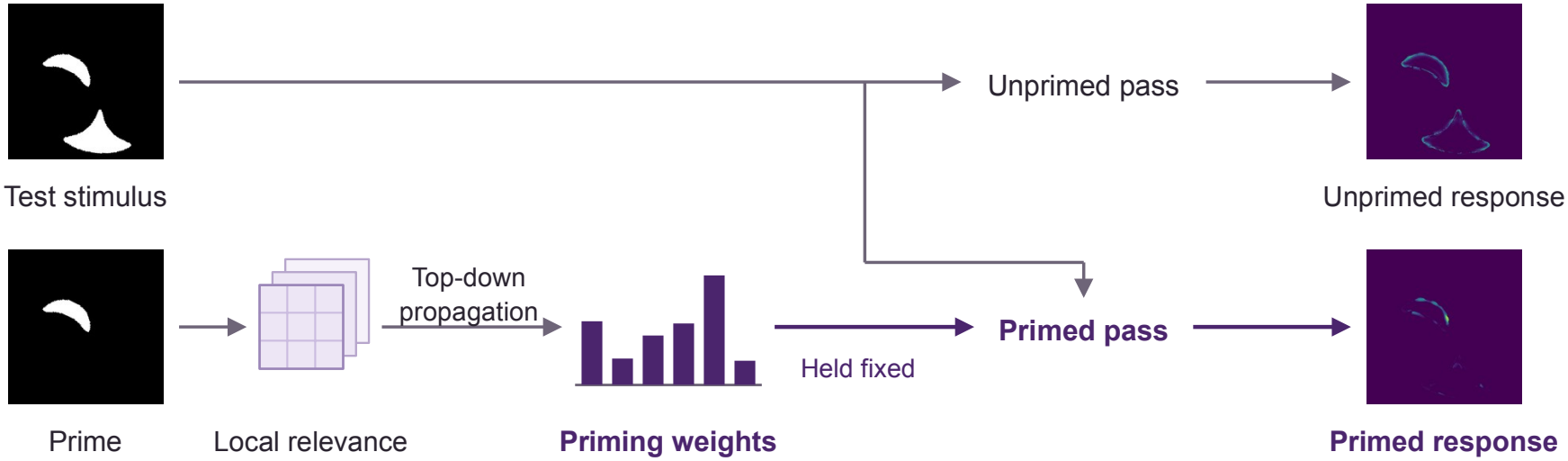
Priming pipeline. An unprimed pass on the prime provides feature responses and local relevance for each component. Top-down propagation combines this local relevance with propagating weights to compute the priming weights. The resulting priming weights are held fixed during processing of the test stimulus. The two response maps are normalized separately for display.

Top-down propagation starts at pooled curvature, the highest layer of the analytical hierarchy. We identify the highest-scoring feature channel and normalize the other channels relative to it. The strongest channel retains a weight of 1. Channels with similar scores also receive weights near 1, whereas weaker channels receive smaller weights closer to the weight lower bound. Together, these values form the weighting profile for this component.

We then pass each weight to the connected component at the next lower level, where the current weight is now acting as the parent weight for that lower level component. At the lower component, we again calculate the local relevance of its feature channels. Each channel’s local relevance is combined with its corresponding parent, and the resulting weights are normalized within the component. This process is repeated through the connected components until it reaches down to the input, forming a weighting profile across the scales and orientations for each component in the hierarchy.

Finally, we use these weight profiles during a new forward pass on the test stimulus. The stimulus is an image scene containing a target and distractor. The two resulting response maps on the right of Figure 2 show the unprimed response and primed response computed using the priming weights. How we compare the unprimed and primed responses to evaluate the shift in preference is described in Section 4.1.

### 3.3. Method formulation

Our priming formulation starts from the Selective Tuning framework (Tsotsos et al., 1995; Tsotsos, 2011), adapting its top-down propagation of gating and bias signals that modulate feedforward input into channel-wise feature modulation weights derived from a prime.

Throughout this section, let *l* denote a model layer, *i* a component or cell type, *j* a scale, *k* an orientation, and (*x, y*) a spatial position corresponding to a receptive-field centre. We write *R*_*l,i,j,k*_(*x, y*) for the response at that position and *R*_*l,i,j,k*_ for the complete spatial map of the same channel. For components with scale-specific maps but no orientation channels, *k* is omitted. The superscript prime denotes the unprimed response to the prime image, while primed denotes the response to the test image with priming weights applied.

Before detailing how priming modulates feature responses, we first formulate how these responses are computed without priming.

#### Unprimed computation

Without priming, each feature channel computes its response based on the responses of the connected cells in the preceding layer. We express this computation as

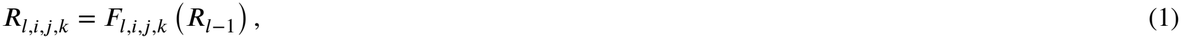

where *R*_*l*−1_ denotes the collection of response maps from the preceding layer and *F*_*l,i,j,k*_ denotes the fixed SparseShape computation for the corresponding feature channel.

Priming relies on modulating the contribution of each feature channel to the next layer computation while keeping the underlying computation *F* unchanged. Figure 3 shows how we obtain and apply these modulation weights. We first obtain the local relevance score from the bottom-up response of the prime (Figure 3A). We then combine this local relevance with the top-down parent weights propagated from the higher-level parent component to form the priming weights (Figure 3B). Lastly, we apply these weights during the forward pass on the subsequent test stimulus (Figure 3C).

**Figure 3:**
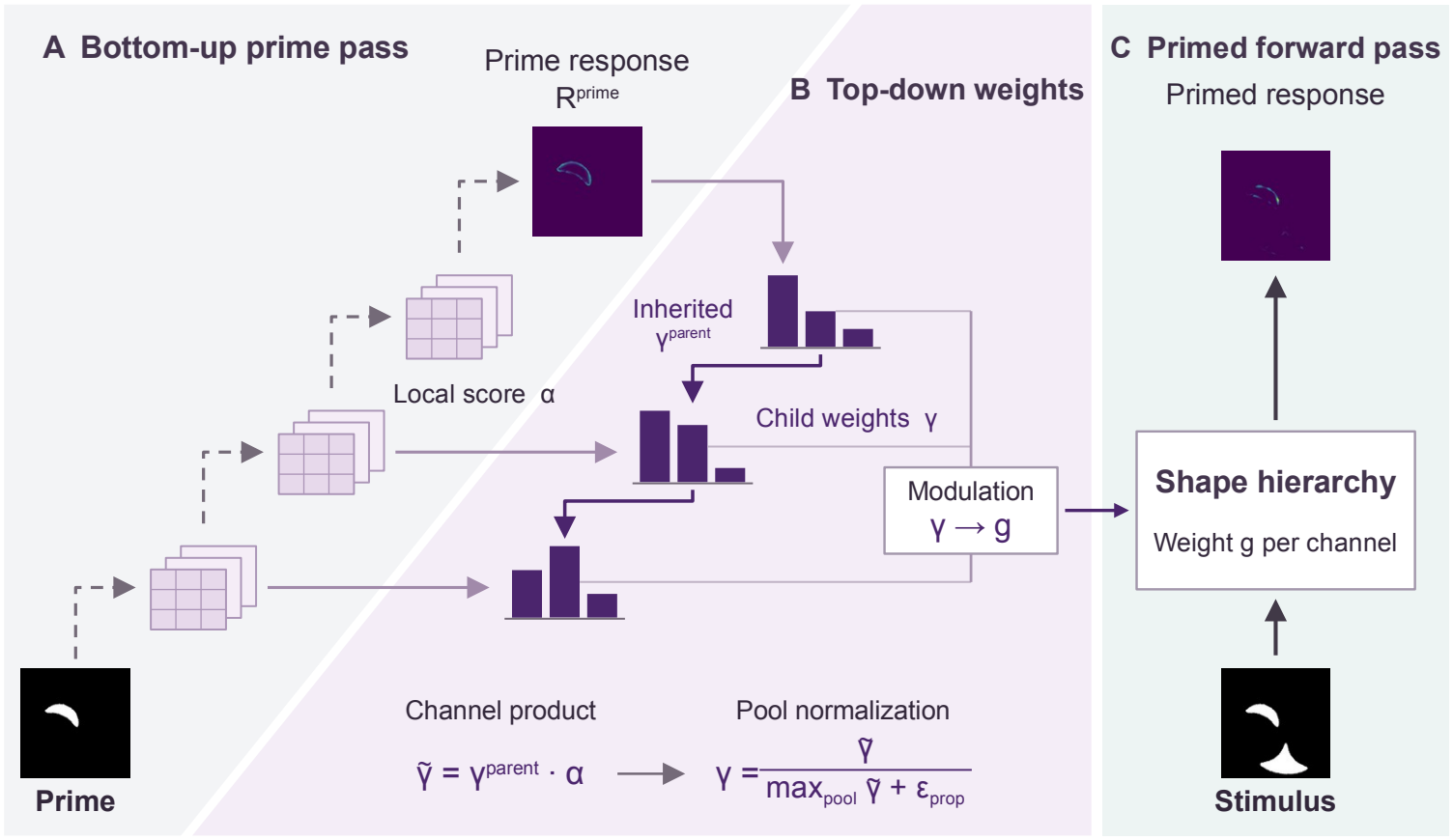
Priming formulation. (A) The bottom-up pass provides the prime response and local channel scores *α* (Eq. 2a). (B) Each child channel combines its local score with the inherited parent weight and normalizes the product within its pool (Eqs. 3a and 3b). (C) The modulation rule maps the resulting weights *γ* to gains *g*, which are applied per channel during the forward pass on the test stimulus (Eqs. 6 and 7).

#### Prime-response scoring

As shown in Figure 3A, passing the prime image through the unprimed model gives response 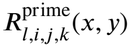. Based on this response, we use a scoring function to obtain a local relevance score *S*_*l,i,j,k*_ for each channel. How important or relevant a channel is can be represented through different metrics: it could be the magnitude of the response, how concentrated the response is, how strongly neighbouring pixels are responding together, or a combination of these properties.

In our default condition, we score based on the structural coherence in combination with the total normalized response energy. Appendix D details the five scoring functions we designed, and Section 4.3.4 compares their effects on priming.

Let *K*_*l,i*_ be the pool of competing channels in component *i* at layer *l*. Most components have six scales and 12 orientations. The scores form the component’s prime-derived relevance profile.

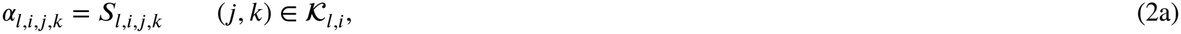

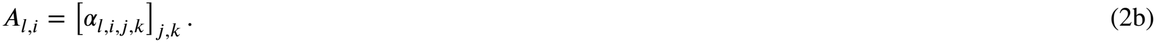

#### Weight propagation

Following Figure 3B, at each level of the hierarchy, the local relevance score obtained during the bottom-up pass is combined with the inherited weight from the higher-level component. Each channel of the current component (*l, i*) inherits 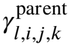 from a connected higher-level component, corresponding to the same scale *j* and orientation *k*. The initial parent weights are set as 1, forming a neutral top-down prior.

When a higher-level component has fewer channel dimensions, its weights are broadcast to match the current component dimension. For example, at pooled curvature, its scale weight is repeated across all 12 orientations, forming the 6 × 12 array the child component expects. This broadcast inherited weight is then combined with local relevance to form the child component’s weight, which then becomes the parent weight of the next level of propagation:

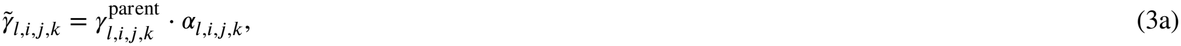

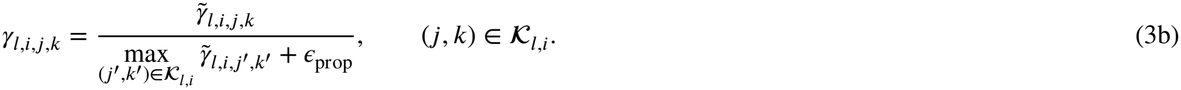

The small positive constant *ϵ*_prop_ prevents division by zero.

##### Multiple-parent propagation

In the feedforward pass, the response maps *R*_*l,i,j,k*_ of component (*l, i*) can contribute to several higher-level components (*h, a*). For example, in Figure A.1 (Appendix A), both the simple and complex subtype pools send outputs to ES degree and ES direction, so each pool receives top-down weights from more than one higher-level parent. Tracing each connection during top-down propagation forms a separate feedback route from parent (*h, a*) to the current component (*l, i*). The product and normalization above are calculated separately for each route.

Let 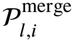 be the set of parents whose routes converge at (*l, i*), and let 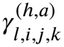 be the finalized weight arriving from parent (*h, a*), corresponding to the current component’s scale-orientation channels. Each top-down route supplies a parent weight for each channel. Since each channel can receive multiple parent weights, we take the maximum weight across these routes for each channel and normalize the result.

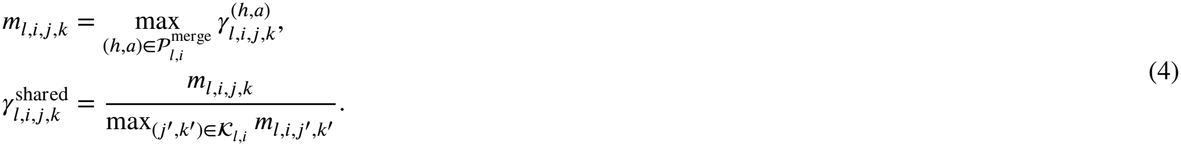

This now becomes the parent weight for downward propagation, while the separate route-specific weights are kept unchanged during the primed forward pass.

The normalized channel weights form the component weight profile. Each component profile provides the parent weights for connected lower components. The complete collection of propagated weight profiles is

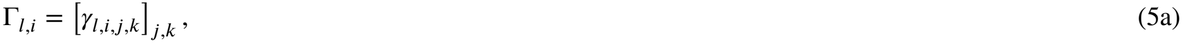

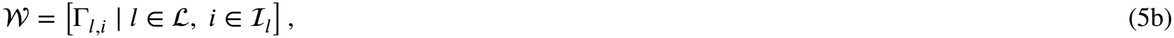

where *L* is the set of layers and *I*_*l*_ is the set of components in layer *l*.

#### Modulation rules

One of the primary goals of this study is to test whether priming is better implemented through suppressive modulation, enhancing modulation, or a combination of both. To test these conditions, before applying the priming weights during the forward pass, we convert each channel’s normalized relevance *γ* ∈ [0, 1] into a forward-pass priming weight *g* according to the modulation rules below (Figure 3B):

- *Suppression: g* = 0.01 + 0.99 *γ*, mapping weights into [0.01, 1] so the strongest channels retain a weight of 1 and weaker channels are suppressed down to a floor of 0.01.
- *Enhancement:* In the enhancement condition (1-2), *g* = 1 + *γ*, mapping weights into [1, 2]. In the matched enhancement condition (1-100), each effective suppressive weight is multiplied by 100, shifting weights into [1, 100] while preserving the same relative weighting across connections.
- *Balanced: g* = 0.5 + *γ*, mapping weights into [0.5, 1.5].

We included two enhancement conditions to account for the difference in the range of modulation weights. Although suppression (0.01-1) and enhancement (1-2) have approximately the same numerical range width, the weights are applied multiplicatively. Under suppression, the contribution of a feature response can be reduced to as little as 1% of its original value with the weight applied, whereas under enhancement (1-2) this ratio of contribution can only be at most doubled. To examine whether this difference affects priming, we included a matched enhancement condition (1-100), which preserves the relative weighting power in relation to suppression.

#### Primed computation

As shown in Figure 3C, for a given prime, the model applies the priming weight *g* derived from *W* while processing the test stimulus. The primed computation is

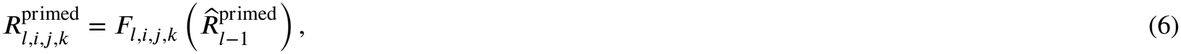

where 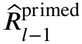 denotes the collection of weighted response maps from the preceding layer.

The weighted response map passed to subsequent stages is

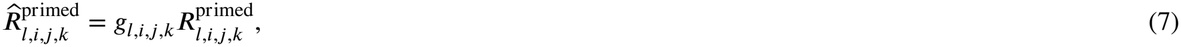

where each *g*_*l,i,j,k*_ is applied across all spatial positions in its corresponding response map.

## 4. Results

### 4.1. Priming trials, Dataset and Response metrics

Following the Posner cueing procedure described earlier, we first present an object as a prime. We then show a scene containing the primed object and the other object, which are referred to as the target and the distractor, respectively. For the same scene, we compare the unprimed response with the response computed after applying the priming weights derived from the prime.

Figure 4a shows the 50 composite scenes used in our experiment. We sampled shapes from the 366-shape stimulus set of Pasupathy and Connor (2001), the same shape set used to evaluate SparseShape (Mehrani and Tsotsos, 2023), and placed them into composite scenes to stay within the processing capability of the model. Each scene contains a target and a distractor. We used each object as the prime in turn, reversing the roles of target and distractor (Figure 4b). This gives 100 priming trials per modulation condition across the 50 scenes. The 100 prime images are shown in Figure B.1 in Appendix B.

**Figure 4:**
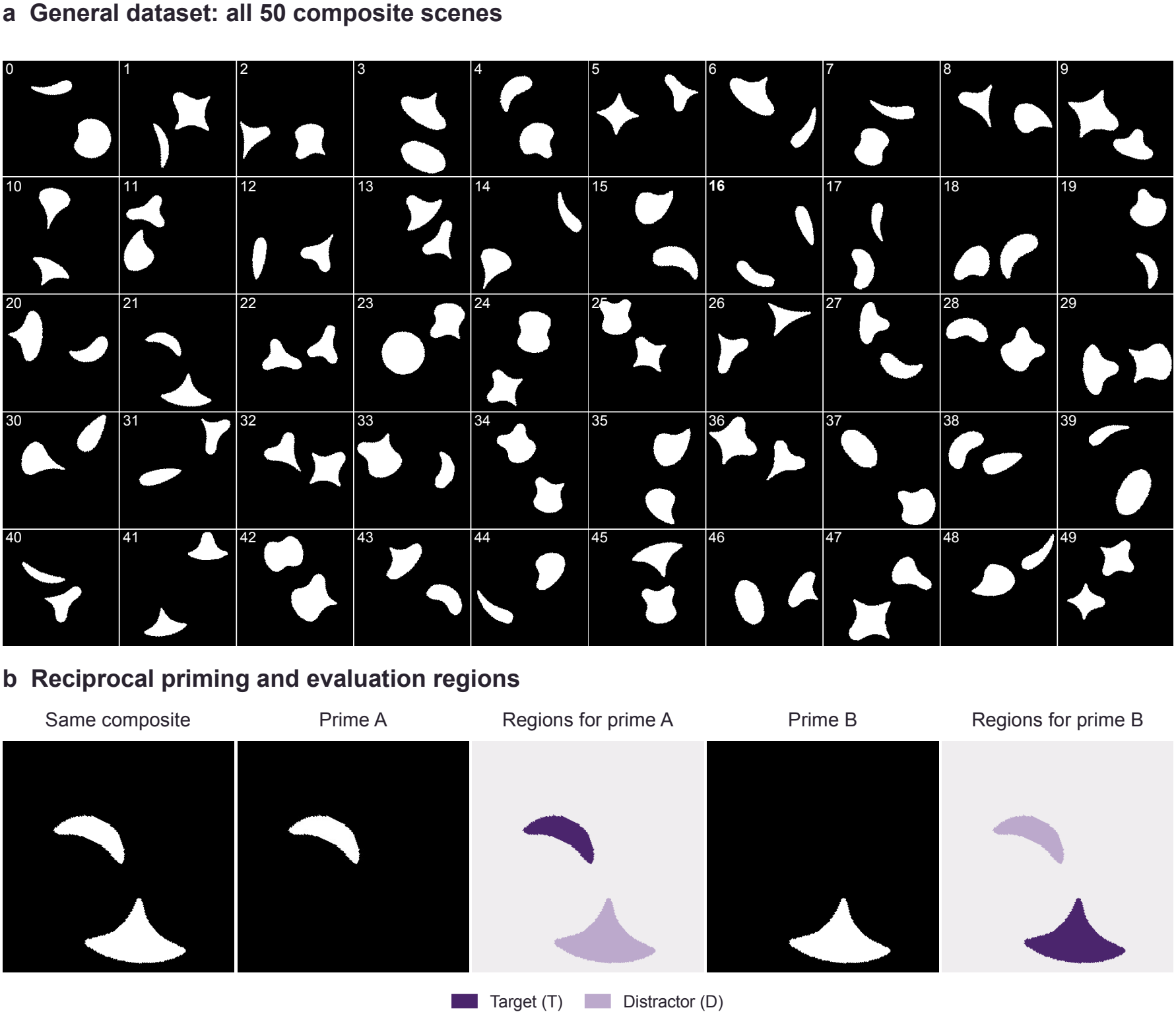
Dataset and evaluation regions. (a) The 50 composite scenes used in the priming experiment. (b) An example of reciprocal priming within the same composite scene. The primed object forms the target region (dark purple), while the other object forms the distractor region (light purple). Switching the prime reverses the roles of the target and distractor.

Because we are interested in how priming shifts preference within a given model rather than comparing task performance across different models, we evaluate the primed model against its own unprimed baseline. We compare the model’s responses to the same scene before and after priming to measure how much its preference shifts toward the target relative to the distractor.

To measure the response to each object separately, we construct two binary masks for each scene. The target and distractor masks are formed from the silhouette of each of the corresponding objects at their positions in the scene. When we switch the prime, the corresponding masks also exchange their roles. We then apply the same two masks to both the unprimed and primed response maps and measure how much the preference has shifted (Figure 5A).

**Figure 5:**
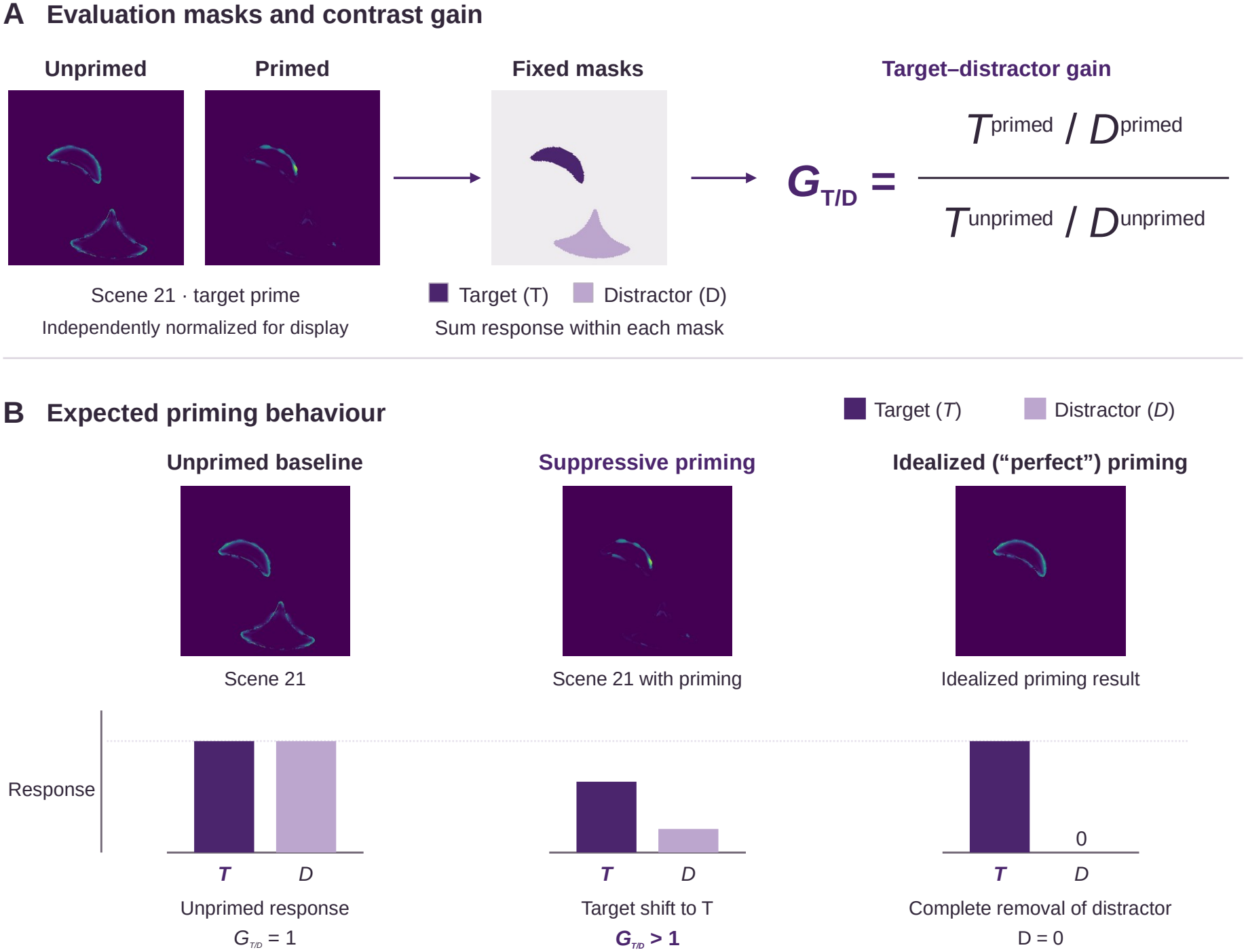
Evaluation and expected priming behaviour. (A) Unprimed and primed responses to scene 21 are normalized separately for display. The same masks are applied to both raw response maps to calculate target-distractor gain (Eq. 8). (B) Example responses illustrate how reducing the distractor response more than the target response shifts preference toward the target (*G*_*T* /*D*_ >1). Complete suppression of the distractor is shown as an idealized case.

Let *T* and *D* denote the summed absolute unprimed or primed pooled curvature responses within the target and distractor masks. Target-distractor contrast gain is defined as

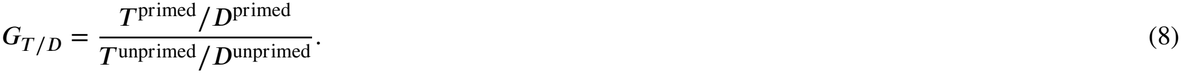

We divide the ratio after priming by the ratio before priming to measure whether the response shifted toward the target. A gain of 1 means the two ratios are equal, so the target’s relative response stayed the same. A gain above 1 means the ratio increased in favour of the target, and a gain below 1 means it decreased.

Figure 5B illustrates the expected shift in preference. In an idealized case, a perfect prime would completely suppress the response to the distractor while retaining every response to the target. However, in the practical scenario, the target often shares common features with the distractor. This means that completely removing the distractor will also be suppressing features from the target. Therefore, our objective was to shift the model’s preference toward the target, not to completely isolate the target response.

### 4.2. General 50-scene comparison

For each priming trial in Figure 6, the first column shows the test scene and the second column shows the prime. The third column shows the model’s original unprimed response to the scene, and the fourth shows its primed response.

**Figure 6:**
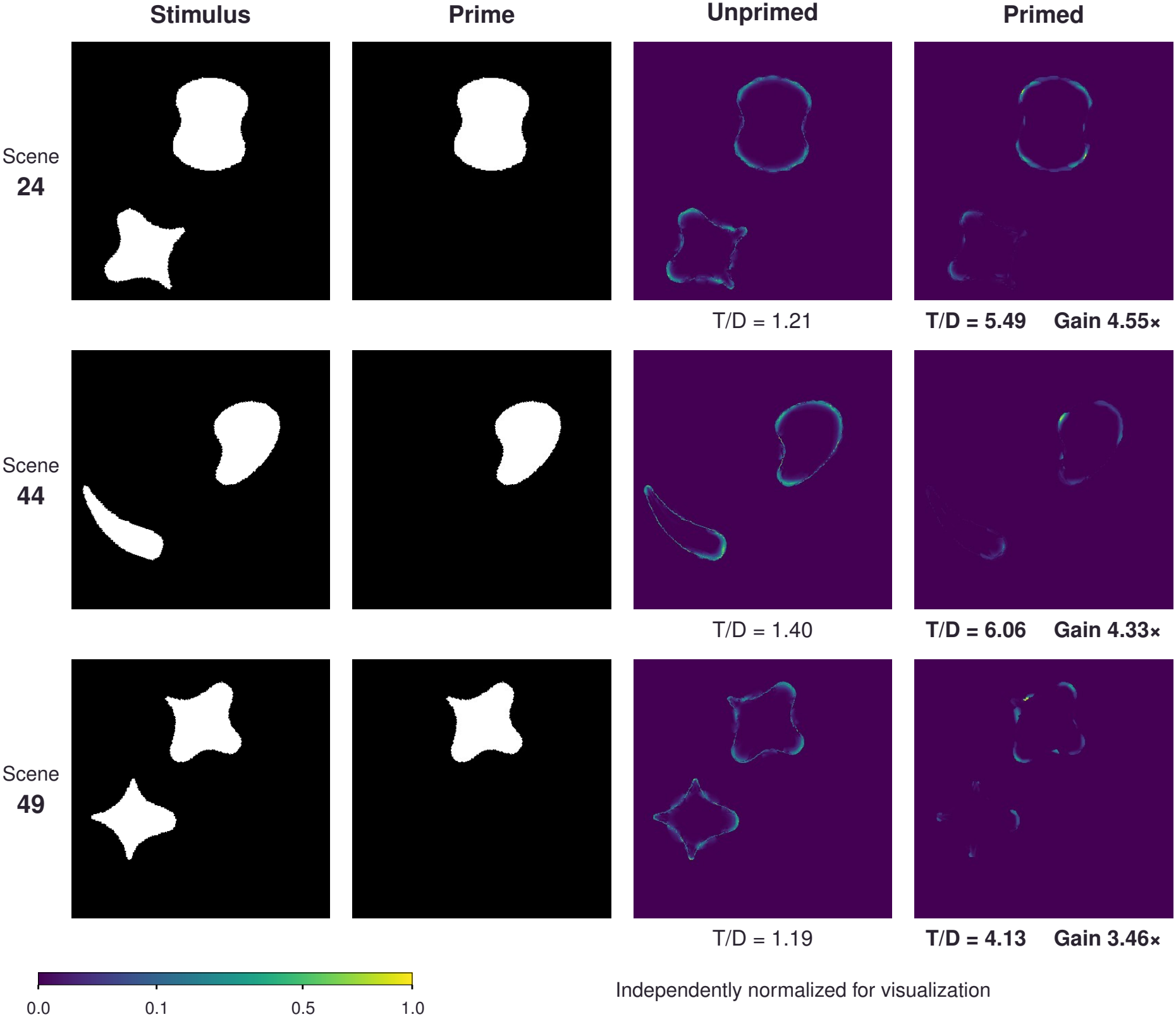
Selected suppressive-priming examples showing the scene, prime, unprimed response, and primed response. The response panels are normalized separately for display, while the reported contrast gains use raw responses.

In the examples shown, a larger portion of the primed spatial response is concentrated around the target. Before priming, the response was more evenly shared by the two shapes. The examples use a 95th-percentile threshold and separate map normalization to aid visualization, as the raw response of the primed feature map tends to be smaller than the baseline response. Since we focus on the shift in target preference and not the response magnitude, the visualization helps show how the response is distributed between the two objects.

Figure C.1 in Appendix C shows the response maps and target-distractor contrast gains for both prime assignments across all 50 scenes.

In the examples shown above, we used suppressive priming to show how the model’s preference shifts toward the target. We are also interested in how much this preference shift differs when we enhance relevant features, suppress less relevant features, or do both. To compare the four modulation conditions, we first average the target-distractor contrast gains obtained from the two priming trials within each scene. We then average these gains across the 50 scenes for each condition.

As shown in Table 1, all four modulation conditions produced a mean contrast gain above 1, indicating that each was able to shift the model’s preference toward the target on average. However, the amount of shift differed across the modulation conditions. Suppression produced the largest mean target-distractor contrast gain (2.668), about double that of standard enhancement (1.320). One interesting thing to note is that increasing the enhancement range from 1-2 to 1-100 gave almost the same mean contrast gain (1.317). Balanced modulation, on the other hand, gave a closer gain of 1.957 to suppression modulation.

**Table 1.**
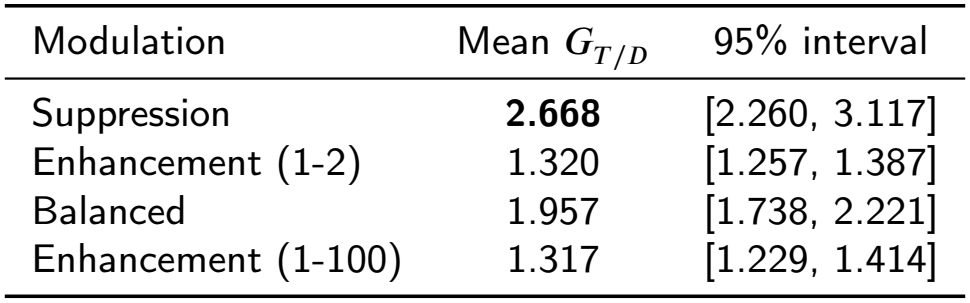
Mean target-distractor contrast gain across the 50 scenes, averaging the two reciprocal primes within each scene. Intervals are 95% scene-level bootstrap confidence intervals (10,000 resamples).

| Modulation | Mean *G<sub>T/D</sub>* | 95% interval |
|---|---|---|
| Suppression | **2.668** | [2.260, 3.117] |
| Enhancement (1-2) | 1.320 | [1.257, 1.387] |
| Balanced | 1.957 | [1.738, 2.221] |
| Enhancement (1-100) | 1.317 | [1.229, 1.414] |

While suppression produced the largest mean contrast gain across the 50 scenes, a scene-level analysis is needed to see whether this is consistent across scenes. For each scene, we subtract the individual contrast gain of all the other modulation rules from that of suppression. A positive difference indicates that suppression produced a larger shift in preference toward the target. We then calculate the mean difference across the 50 scenes and record the number of scenes where suppression produced a larger gain.

Table 2 shows the pairwise differences in target-distractor contrast gain between suppression and the other modulation conditions (see Figure 7). We can see that suppression outperforms enhancement by a large margin. For balanced modulation, the advantage is smaller. Overall, this shows that the advantage of suppression was consistent across most of the scenes tested.

**Table 2.**
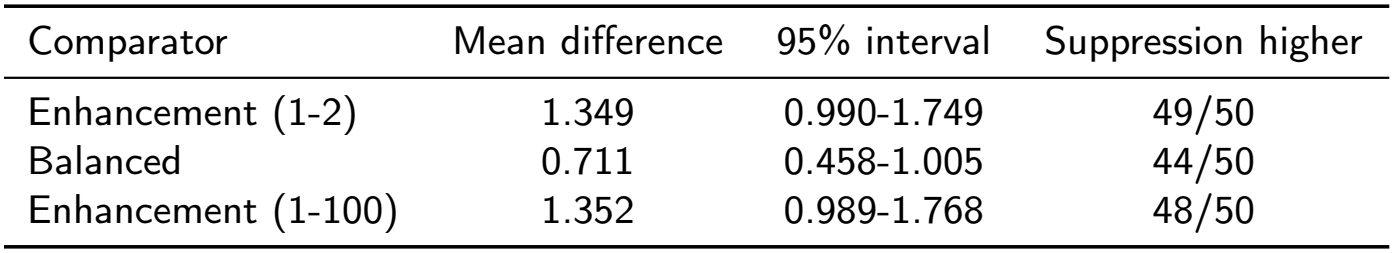
Within-scene target-distractor gain differences (suppression minus comparator), averaged across both primes per scene, with 95% bootstrap intervals. Positive values favour suppression.

**Table 3.** Original max-pooling and modified weighted-sum SparseShape responses to the same 20 unprimed two-object images. Response-pattern cosine compares all response-map values, and channel-profile cosine compares the per-channel sums of absolute responses. All entries are means across the 20 images.

| Component | Response-pattern cosine | Channel-profile cosine |
|---|---|---|
| Simple cells | 0.987 | 0.996 |
| Complex cells | 0.987 | 0.996 |
| MT (ON/OFF pooled) | 0.826 | 0.975 |
| BOS | 0.938 | 0.987 |
| ES degree | 0.915 | 0.974 |
| ES direction | 0.945 | 0.980 |
| ES sign | 0.813 | 0.885 |
| Local curvature | 0.760 | 0.936 |
| Pooled curvature | 0.771 | 0.959 |

**Figure 7:**
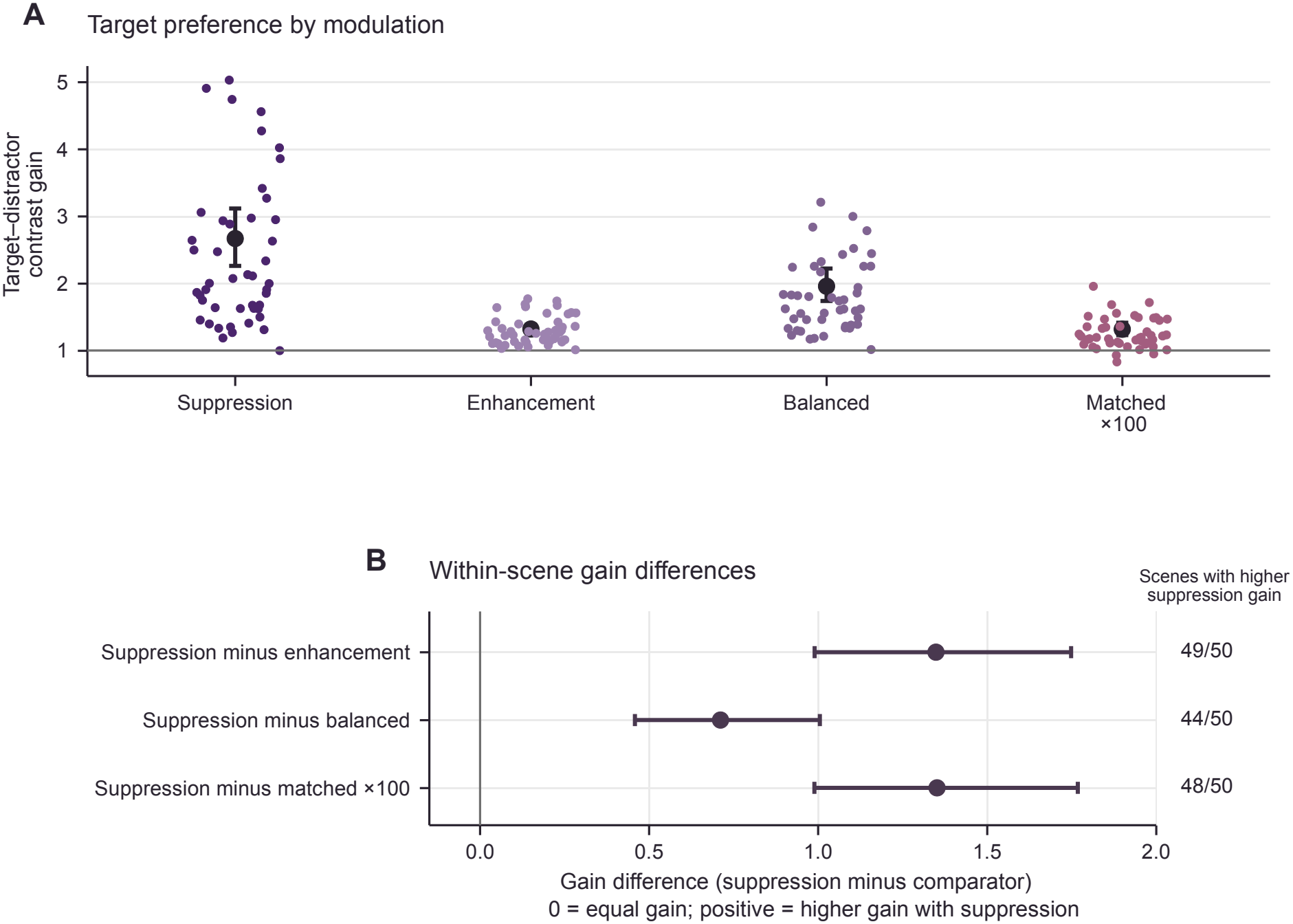
Target-distractor contrast gain under the four modulation rules, corresponding to Tables 1 and 2. (A) Scene gains and condition means, where 1 indicates unchanged contrast. (B) Paired differences between suppression and each comparator, where positive values favour suppression. Counts give the number of scenes with higher suppression gain. Thin bars show scene-level 95% bootstrap intervals. In (A), dots outside each condition’s 1.5 × IQR range are omitted for display only. All summaries retain all 50 scenes and average both primes within each scene. “Matched ×100” refers to enhancement (1-100).

### 4.3. Ablations and supporting analyses

#### 4.3.1. Original and modified SparseShape responses

As mentioned earlier in Section 3.1, we implemented our priming method on a modified version of SparseShape, replacing the max-pooling operation in SparseShape with weighted summation to allow for modulation of individual cell contributions. However, this modification might affect how the model responds to a stimulus. To examine how much this modification affects the model, we compare the original and modified versions on a sample of 20 scenes.

For each scene and component, let 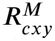 be the unprimed response at channel *c* and position (*x, y*) in model *M*, where *M* = *o* denotes the original model and *M* = *m* the modified model. To compare spatial response patterns, we flatten each response tensor into a vector **r**^*M*^ = vec(*R*^*M*^), keeping channels and positions in the same order. The response-pattern similarity is then

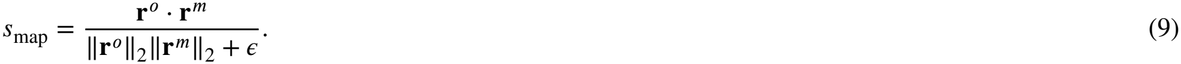

To compare channel profiles, we sum the absolute responses within each channel and express each sum relative to the total response. The channel-profile similarity is then

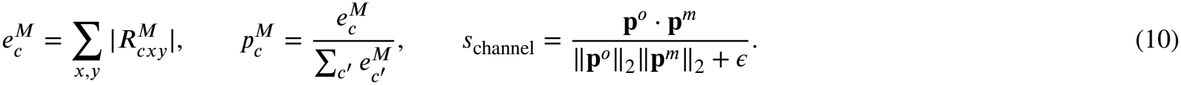

Here *ϵ* = 10^−8^ is used to prevent division by zero. The first measure compares the similarity of each channel’s spatial response at each scale and orientation. The second compares the overall activation profile across feature channels by summing the absolute responses within each channel. We average each similarity across the 20 scenes.

The comparison shows that the original and modified models produced similar spatial response patterns at most stages, with cosine similarities above 0.90. Similarities were lower for MT and ES sign and lowest for local and pooled curvature. For channel-wise similarity, most stages remained close to the original model, with the lowest similarity being 0.885. This suggests that although the spatial responses differed, the general response patterns were similar across scales and orientations.

#### 4.3.2. Switching the prime

One test of priming consistency is to switch the prime between the two shapes in a scene. Does performance stay similar regardless of which shape we use as the prime?

Table 4 shows that when we switch from the first object to the second object as the prime, mean performance stays similar across the 50 scenes for each modulation condition. The priming effect therefore extends to both assignments, although there is some variation between the two.

**Table 4.**
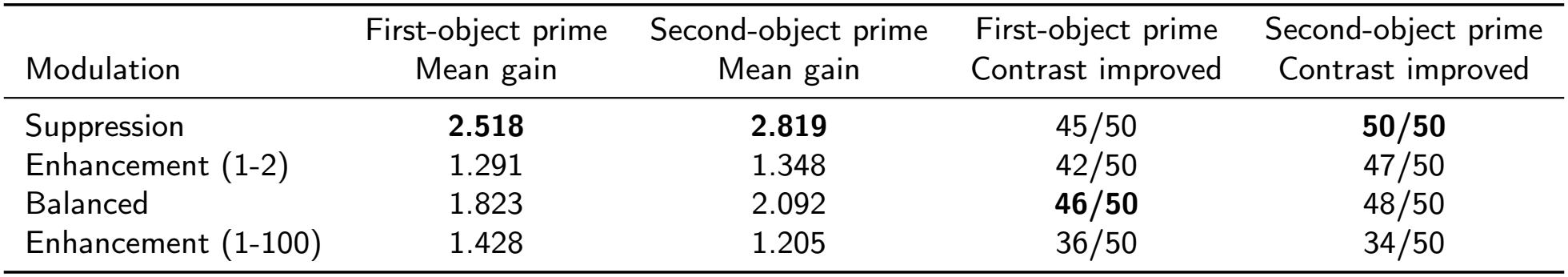
Reciprocal priming on the same 50 scenes, using each object as the prime in turn. Mean target-distractor gains are shown separately for the two prime assignments. The final two columns give the number of scenes with contrast gain above 1 for each assignment, relative to its unprimed baseline.

#### 4.3.3. Learned V4 starting prior

In the original SparseShape model, the V4 module is fitted using an elastic-net model (Zou and Hastie, 2005) to predict the responses of macaque V4 neurons to this 366-shape set from combinations of curvature features (Mehrani and Tsotsos, 2023; Pasupathy and Connor, 2001). Unlike the analytically defined components described in Section 3.1, the weights of this module are learned from biological neuron response data.

Our priming method initiates top-down propagation at pooled curvature with a parent weight of 1 for each scale. V4 on the other hand is a higher-level component in SparseShape and its weights are learned from biological neuron responses. This distinction raises the question of whether a learned prior can provide better top-down guidance for priming.

To examine this, we tested three configurations. In the neutral baseline, we give the model a starting parent weight of 1 at each scale and propagate the weights down. In the other two conditions, we use the learned V4 weight coefficients as a source of top-down guidance. For each prime, we select the V4 neuron that responds most strongly to the prime and extract its learned weight coefficients. Each coefficient can be traced back to the corresponding scale of the curvature input.

Since each scale and curvature sign has weight coefficients corresponding to different spatial positions, we need to combine these coefficients to obtain the starting parent weights. We tested two rules for this transformation. For *sum, then clip*, we sum all coefficients belonging to a particular scale and clip negative sums to zero. For *clip, then sum*, we first clip negative coefficients to zero and then sum the coefficients belonging to each scale to obtain its starting parent weight. *Sum, then clip* therefore allows negative weights to influence the top-down prior, whereas *clip, then sum* considers only positive coefficients.

The results show that using the learned V4 coefficients as starting weights gave no consistent benefit (see Figure 8). The neutral baseline had a higher mean contrast gain than either rule that used the V4 prior as top-down guidance. Both primes improved target-distractor contrast in 45 of 50 scenes under the neutral baseline, more often than under either rule that used the V4 prior as top-down guidance.

**Figure 8:**
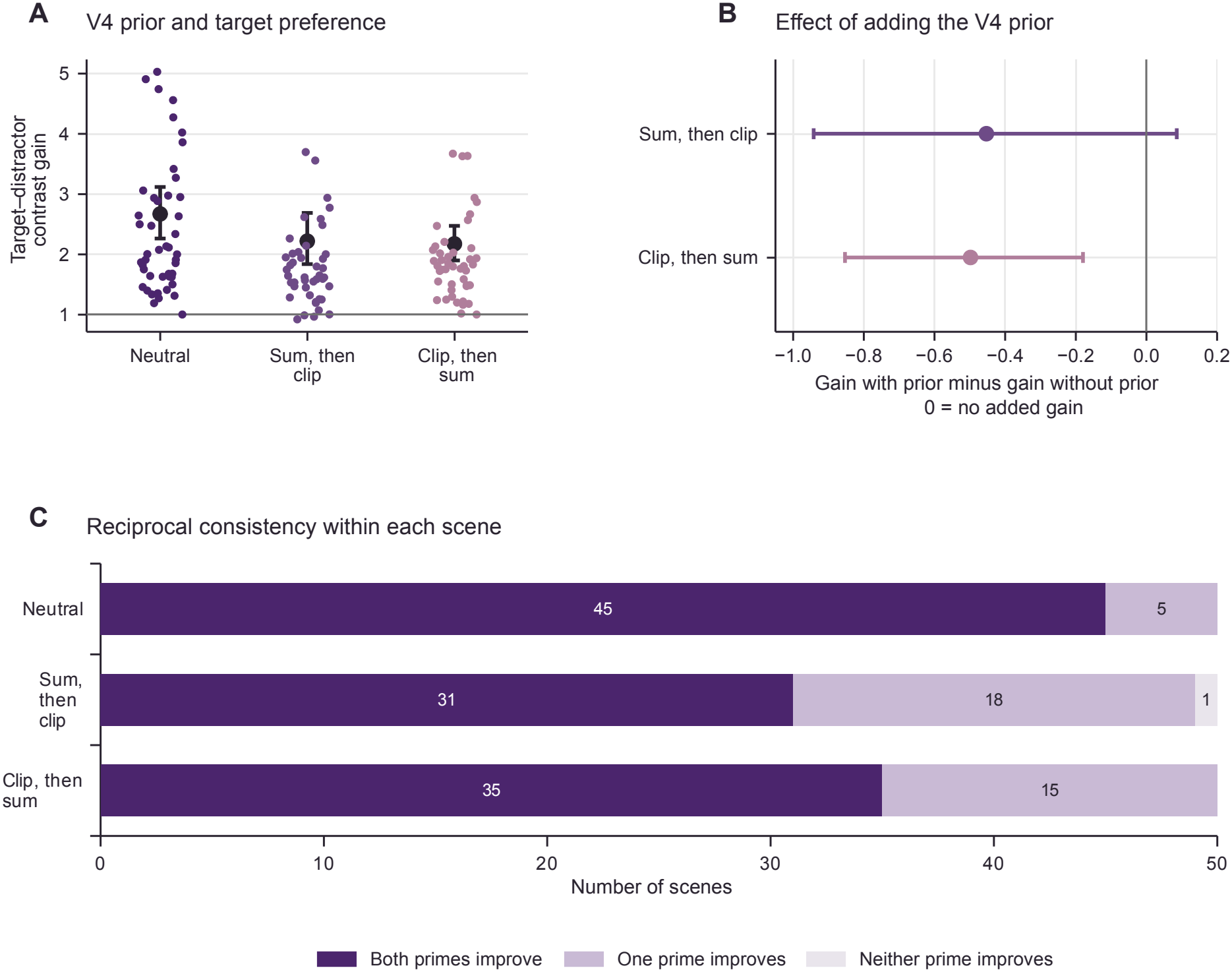
Effect of the learned V4 starting prior under suppressive modulation, corresponding to Table 5. (A) Target-distractor contrast gains for neutral, *sum-then-clip*, and *clip-then-sum* starting priors. (B) Within-scene gain differences (with prior minus neutral), where negative values indicate lower gain after adding the prior. (C) Scenes in which both, one, or neither prime improves contrast relative to its unprimed baseline. In (A), dots outside each condition’s 1.5 × IQR range are omitted for display only, while all summaries retain the full 50 scenes. Thin bars show scene-level 95% bootstrap intervals.

We also examine the performance of each condition at an individual scene level. We subtract the contrast gain under the neutral baseline from those rules that use the V4 prior within the same scene. As shown in Figure 8B, both rules gave negative mean differences, showing a decrease in contrast gain after introducing the V4 prior.

**Table 5.** Suppressive priming with neutral or learned V4 starting weights across the 50 scenes, with 95% bootstrap intervals. Paired differences are learned-prior minus neutral-prior scene gains.

| Starting prior | *G*<sub>*T*/*D*</sub> (95% interval) | Paired difference (95% interval) | Both primes improve |
|---|---|---|---|
| Neutral | **2.668** (2.260-3.117) | - | **45/50** |
| *Sum, then clip* | 2.216 (1.835-2.686) | −0.453 [−0.942, 0.086] | 31/50 |
| *Clip, then sum* | 2.171 (1.896-2.470) | −0.498 [−0.853, −0.179] | 35/50 |

In addition, the consistency of priming is tested under these prior conditions. Figure 8C shows that under the neutral baseline, 45 of 50 scenes improved contrast gain using both primes, compared with 31 and 35 scenes under the two other conditions. This shows that when using the V4 prior as top-down guidance, priming is less consistent across primes.

#### 4.3.4. Local relevance scoring

We compared the five local relevance scoring functions in Appendix D on the first 20 scenes of the general dataset, using the first object as the prime. Suppressive modulation and the neutral starting prior were fixed across the different scoring functions.

Table 6 shows that the choice of scoring function affected both the target-distractor contrast and consistency across scenes. Maximum activation gave the weakest results and did not reliably improve contrast. Total energy and hybrid Gini reached similar mean target-distractor gains to the default rule, but they were less consistent across scenes. Structural coherence alone gave a smaller mean gain but improved contrast in 16 scenes. While hybrid structural coherence produced the largest mean contrast gain by only a small margin, it has the most consistent improvement across scenes (18/20).

**Table 6.** Mean target-distractor contrast gains at pooled curvature for five local relevance scoring functions on the first 20 scenes (first object as prime), with 95% bootstrap intervals for *G*_*T* /*D*_.

| Scoring function | Mean *G*<sub>*T*/*D*</sub> | 95% CI | Scenes with *G*<sub>*T*/*D*</sub> > 1 |
|---|---|---|---|
| Hybrid structural coherence (default) | **2.061** | [1.609, 2.599] | **18/20** |
| Maximum activation | 1.208 | [0.936, 1.505] | 12/20 |
| Total energy | 2.020 | [1.490, 2.566] | 14/20 |
| Hybrid Gini | 2.053 | [1.516, 2.612] | 14/20 |
| Structural coherence | 1.512 | [1.217, 1.855] | 16/20 |

#### 4.3.5. Feature overlap

One limitation of feature-based priming is that the two objects in the composite scene may share features even when they appear visually distinct. For each scene, the feature overlap score measures how similar the two objects are in feature space.

For component *i* in layer *l*, let 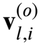 contain the absolute unprimed responses summed within object *o*’s mask, with one entry per feature channel. Feature overlap *O*_*l,i*_ is formulated as their cosine similarity between the two objects:

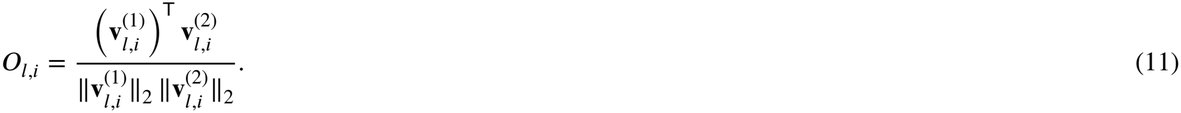

Table 7 compares mean feature overlap and target-distractor contrast gain across components. In the early stages, such as simple and complex cells, the two objects have high feature overlap and the priming gain stays close to baseline. At the later shape-related stages, such as ES sign and local curvature, feature overlap decreases noticeably while target-distractor contrast gain rises, showing that stronger priming occurs where the two objects’ feature profiles are more distinct.

**Table 7.**
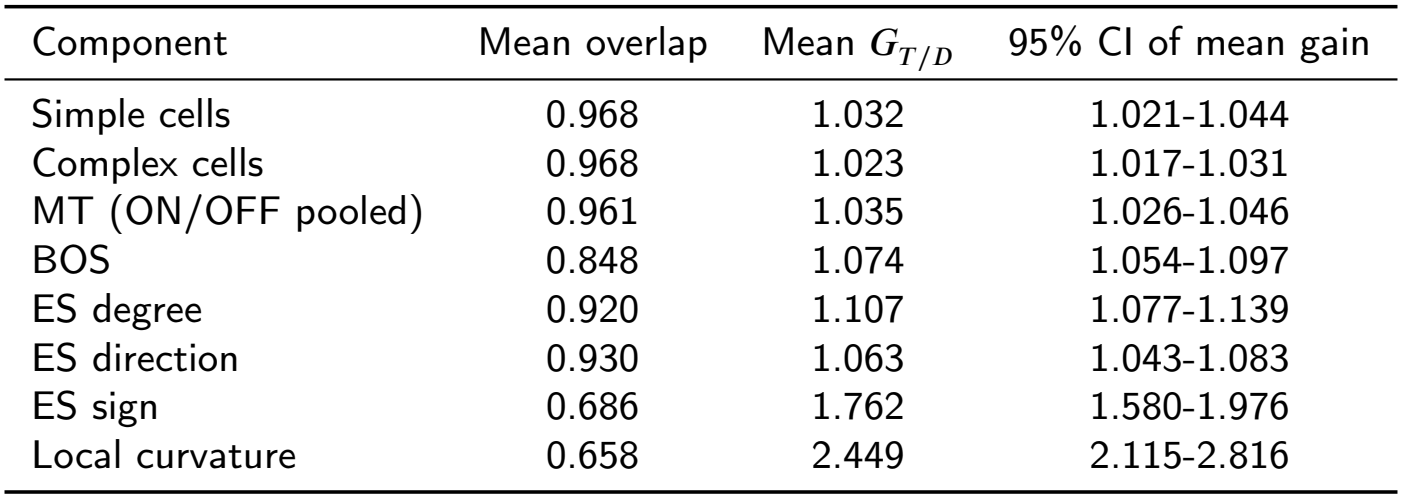
Mean feature overlap and suppressive target-distractor contrast gain by component across the 50 scenes, with 95% bootstrap intervals.

| Component | Mean overlap | Mean *G*<sub>*T/D*</sub> | 95% CI of mean gain |
|---|---|---|---|
| Simple cells | 0.968 | 1.032 | 1.021-1.044 |
| Complex cells | 0.968 | 1.023 | 1.017-1.031 |
| MT (ON/OFF pooled) | 0.961 | 1.035 | 1.026-1.046 |
| BOS | 0.848 | 1.074 | 1.054-1.097 |
| ES degree | 0.920 | 1.107 | 1.077-1.139 |
| ES direction | 0.930 | 1.063 | 1.043-1.083 |
| ES sign | 0.686 | 1.762 | 1.580-1.976 |
| Local curvature | 0.658 | 2.449 | 2.115-2.816 |

#### 4.3.6. Prime-location pilot

One important property of feature-based priming is the ability to prime for a target regardless of where it will appear in the next scene. In this experiment, we tested the robustness of the method to changes in the location of the prime. For each prime, we compared priming at the original location with priming at a shifted location. If priming is invariant to the location of the prime, we would expect contrast gain to stay within a similar range.

Across the two conditions in Table 8, the means differed by about 1%, the same goes for the median, indicating negligible effect in terms of change in prime location.

**Table 8.**
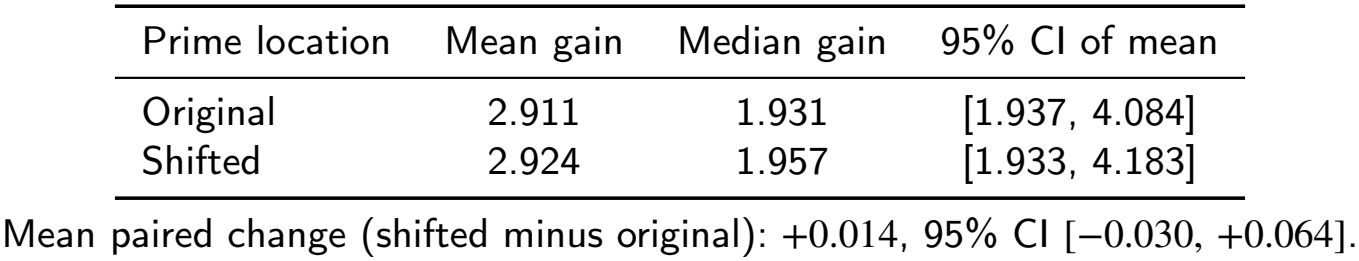
Target-distractor contrast gain at pooled curvature under suppressive priming in a 10-scene location-shift pilot. Only the prime was translated, while the composite scenes and evaluation masks were unchanged. We averaged *G*_*T* /*D*_ across both prime assignments within each scene and calculated 95% bootstrap intervals by resampling the 10 scenes with replacement 10,000 times.

| Prime location | Mean gain | Median gain | 95% CI of mean |
|---|---|---|---|
| Original | 2.911 | 1.931 | [1.937, 4.084] |
| Shifted | 2.924 | 1.957 | [1.933, 4.183] |

Mean paired change (shifted minus original): +0.014, 95% CI [−0.030, +0.064].

## 5. Discussion

### 5.1. Modulation differences

One dominant approach to network modulation is to give more weight to task-relevant features (Wolfe, 1994; Desimone and Duncan, 1995; Navalpakkam and Itti, 2005). We used suppression, as Selective Tuning prescribes, and found that it generally outperformed enhancement in shifting the model’s preference toward the target.

What makes this result interesting is that it shows stronger target preference does not require an increase to the target’s absolute response. Under suppression, the responses to both objects decreased, yet the target retained a larger portion of its unprimed response than the distractor (Table E.2 and Figure E.1 in Appendix E). Separating the two objects without amplifying overall activity is also consistent with Selective Tuning’s emphasis on suppressing competing inputs rather than boosting the target.

One question that appears is whether the advantage of suppression originates from the differences in the range of modulation weights. The numerical ranges of modulation weights for suppression (0.01-1) and enhancement (1-2) have nearly the same width. Since the weights are multiplicative, the ratio between two weights determines how strongly one connection is weighted relative to another. The suppressive weights allow up to a 100-fold difference between connections, while the enhancement weights allow up to only a twofold difference. To check whether this difference would explain the smaller gain under enhancement, we converted and multiplied each effective suppressive weight by 100 to create a matched enhancement condition. This kept the relative weighting across connections the same. However, under this condition, suppression still produced the larger increase in target-distractor contrast.

### 5.2. Impact of replacing max pooling with weighted summation

One potential concern is how much replacing max pooling with weighted summation in SparseShape changes the model’s behaviour. As we have shown in Table 3, the channel-level similarity remains high across most of the early stages, including cells such as simple and complex cells. However, the changes start to become noticeable for spatial-level similarity as it goes deeper in the model.

Replacing max pooling with weighted summation could potentially affect priming itself. Since we derive the weights from the model’s response to the prime, changes in which channels respond, or in their spatial response patterns, could change the weights and the size of the shift toward the target. In our comparison, the two models had similar channel profiles, with cosine similarities ranging from 0.885 to 0.996, whereas the spatial responses changed more noticeably at ES sign and local curvature.

Because our priming weights are assigned per channel and applied uniformly across space, the high channel-profile similarity suggests that the modified model still activates largely the same feature channels as the original model. The spatial differences in the deeper stages could potentially still affect the effects of the priming target shift, since local relevance scoring also depends on spatial structure. However for our purpose, the retained feature hierarchy, connections, and channel profiles make the modified model sufficiently similar to study priming. Our main question is whether priming can shift the response preference of a given model, and we evaluate the priming effect within that same modified architecture rather than against the original max-pooling baseline.

Weighted summation lets us adjust how much each connected input contributes during priming. This is an essential constraint of the priming method. This choice was motivated by Selective Tuning, which proposes that top-down selection can favour a stimulus by suppressing competing inputs in the visual hierarchy (Tsotsos et al., 1995). This competition requires access to each input’s contribution. This enables us to test whether reducing the contribution of less relevant inputs is enough to make the primed object stand out from a distractor.

### 5.3. Impact of learned V4 prior and top-down propagation

The V4 module in SparseShape learns which combinations of curvature features contribute to the responses of shape-selective neurons in V4. As processing moves through SparseShape, later stages combine simpler features into more complex shape representations. We expected the learned V4 weights to provide better top-down guidance for priming than neutral starting weights because V4 is the endpoint of SparseShape and its weights capture selectivity for combinations of curvature features.

However, both V4 prior rules gave lower mean contrast gains than the neutral starting weights, though the paired decrease was clearest for *clip, then sum*. Its 95% interval lay entirely below zero, while the interval for *sum, then clip* included zero.

The purpose of priming is to shift the model’s preferences to select the primed object when presented with competing stimuli. However, when we introduced the learned V4 prior, this ability decreased. Without the learned prior, priming improved target-distractor contrast for both prime assignments in 45 of the 50 scenes. With the learned V4 prior, this dropped to 31 and 35 scenes, depending on how the coefficients were combined. These results suggest that using the learned V4 weights as a source of top-down guidance was detrimental to the model’s ability to selectively favour the primed object.

But why did the V4 prior work less effectively as top-down guidance? One possible explanation is the shift in representation between the analytically defined lower layers and the V4 stage, where an elastic-net readout is fitted to predict macaque V4 responses from combinations of curvature features (Mehrani and Tsotsos, 2023; Pasupathy and Connor, 2001). Because those learned coefficients are optimized to match biological neuron responses rather than preserve direct links to lower-stage shape parts, summing them by scale may give less useful starting weights than allowing the prime’s own feature responses at pooled curvature to guide propagation.

### 5.4. Feature overlap effects on priming effectiveness

Across the hierarchy in Table 7, target-distractor contrast gain increases almost monotonically from the early stages to local curvature. Why do the early layers show smaller priming effects than the later layers?

Early visual layers encode broad low-level features that are shared by both objects. As a result, many of the same channels respond to the target and the distractor. Adjusting the weights of those channels therefore affects both shapes together. As it gets deeper in the hierarchy, at stages such as ES sign and local curvature, the model develops more shape-specific features and the two objects’ feature profiles start to diverge. Because those responses overlap less, the weights derived from the prime can act more selectively on the target than on the distractor.

This suggests that priming is more effective when the features of the target and distractor are more easily separable. Across the stages we compared, lower feature overlap generally paired with larger target-distractor contrast gains.

### 5.5. Robustness of the model

As shown in the prime assignment experiment, the model performs similarly when we switch the priming target assignment under suppressive modulation. This means that the priming effect is not tied to a single target assignment and that the model dynamically updates its weights for each independent priming stimulus.

Another property is the location invariance of feature-based priming. The priming method uses no information about the target’s location, so we would expect priming to be insensitive to the position of the prime. The 10-scene trials support this property, moving the same prime stimulus to a different location produced little change in contrast gain.

Together, these results show that the priming method is robust across the conditions tested. However, one potential limitation is how the model handles rotations of the priming stimulus. A rotated prime may still look like the same shape to a human observer, but if the rotation changes the feature responses used to derive the priming weights, it can effectively act as a different shape cue for the model and may therefore reduce the effectiveness of priming.

### 5.6. Implications for future work

From the results, we have shown that feature-based priming can improve target-distractor contrast in two-object scenes under several controlled conditions. The priming weights are derived from the prime and applied across the test scene. The same procedure should be able to be used in scenes with more than two objects. The formulation of the priming method did not make any assumption on the number of objects appearing in the scene. A next step would be to test how well the model distinguishes the target when several distractors are present.

Another direction would be to test priming using natural scenes. This depends on how well the model can process them compared with the simple curvature shapes used in this paper, which SparseShape was designed to represent.

While the priming method is designed independently of the base model, implementing the top-down pathway still requires us to take the specific connections within the hierarchy into consideration. A next step would be to apply the priming method to another biologically motivated model of human vision to test whether it will generalize.

## 6. Conclusion

In this work, we tested whether feature-based priming can shift a biologically motivated visual model toward a target shape when a distractor is present. We derived priming weights from a prime, propagated them top-down through SparseShape while combining them with local relevance, and compared this method under four modulation conditions across 50 two-object scenes. Suppression consistently outperformed enhancement in separating the primed target from the distractor, shifting preference toward the target even while reducing responses to both objects. Across the model’s hierarchy, priming was strongest at later shape-selective stages where the two objects’ feature profiles overlapped less, and the effect held when we switched the prime between objects as well as when the prime is shifted. Although top-down modulation often revolves around enhancing relevant features, these results show that suppressing less relevant pathways can be a more effective way to establish feature preference in a hierarchical visual network.

## Acknowledgments

We thank Paria Mehrani for her early-stage guidance during the first author’s master’s thesis, which led to this paper. We also thank Tiffany Wu for helpful discussions on the ideas explored here.

## Funding

This research was supported by: the Air Force Office of Scientific Research, USA (award number FA9550-22-1-0538); the Canada Research Chairs Program (Grant Number 950-231659); and the Natural Sciences and Engineering Research Council of Canada (Grant Number RGPIN-2022-04606).

## Data and code availability

The priming implementation, modified SparseShape model, single-trial evaluation script, synthetic example, and scene-generation code are publicly available at https://gitlab.nvision.eecs.yorku.ca/ychow/feature-based-inhibitory-priming. The 366 source shapes used to construct the 50 two-object test scenes are from Pasupathy and Connor (2001) (stimulus generation files are available at https://depts.washington.edu/shapelab/resources/p-c-2001) and are not redistributed in the repository. Using those source shapes, the 50 test scenes in this study can be regenerated with the provided `generate_data.py` script `(seed=42)`. The base SparseShape model and V4 fitting code follow Mehrani and Tsotsos (2023).

## Declaration of competing interests

The authors declare that they have no competing interests.

## Declaration of generative AI and AI-assisted technologies in the writing process

Following the completion of the initial draft, the authors used large language model assistants (ChatGPT and Gemini) to suggest grammatical corrections and improve the phrasing for clarity and readability of the text. The authors reviewed the suggestions, revised the text as needed, and take full responsibility for the content of the published article.

## A. Detailed SparseShape architecture

**Figure A.1:**
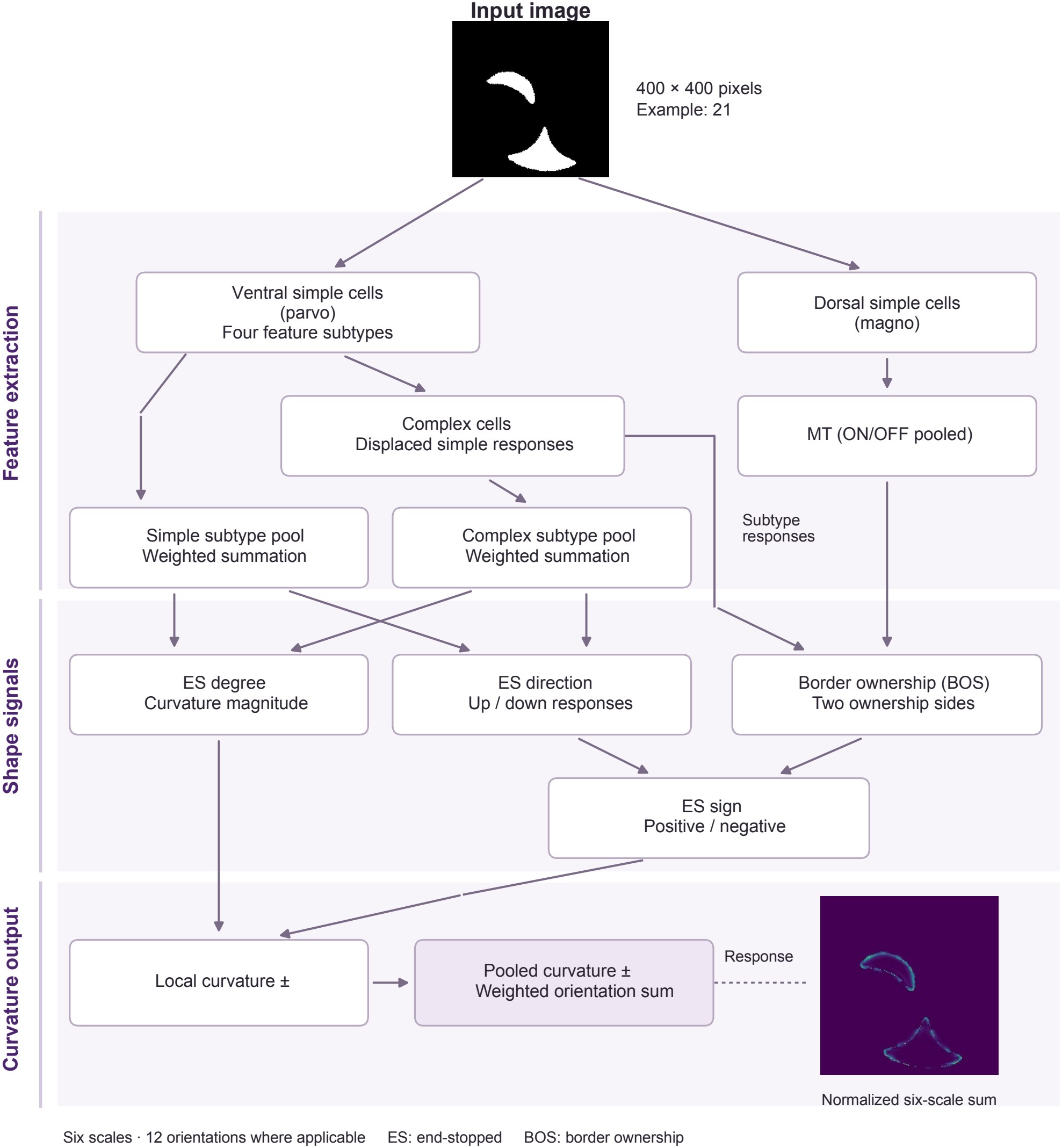
Feature hierarchy of the priming-compatible SparseShape model. Arrows show the active feedforward connections through the ventral shape and dorsal context pathways. Local curvature combines end-stopped (ES) degree and sign responses, and weighted orientation summation produces the pooled curvature output used for evaluation. The input and normalized response show scene 21.

## B. Primes for the 50-scene dataset

**Figure B.1:**
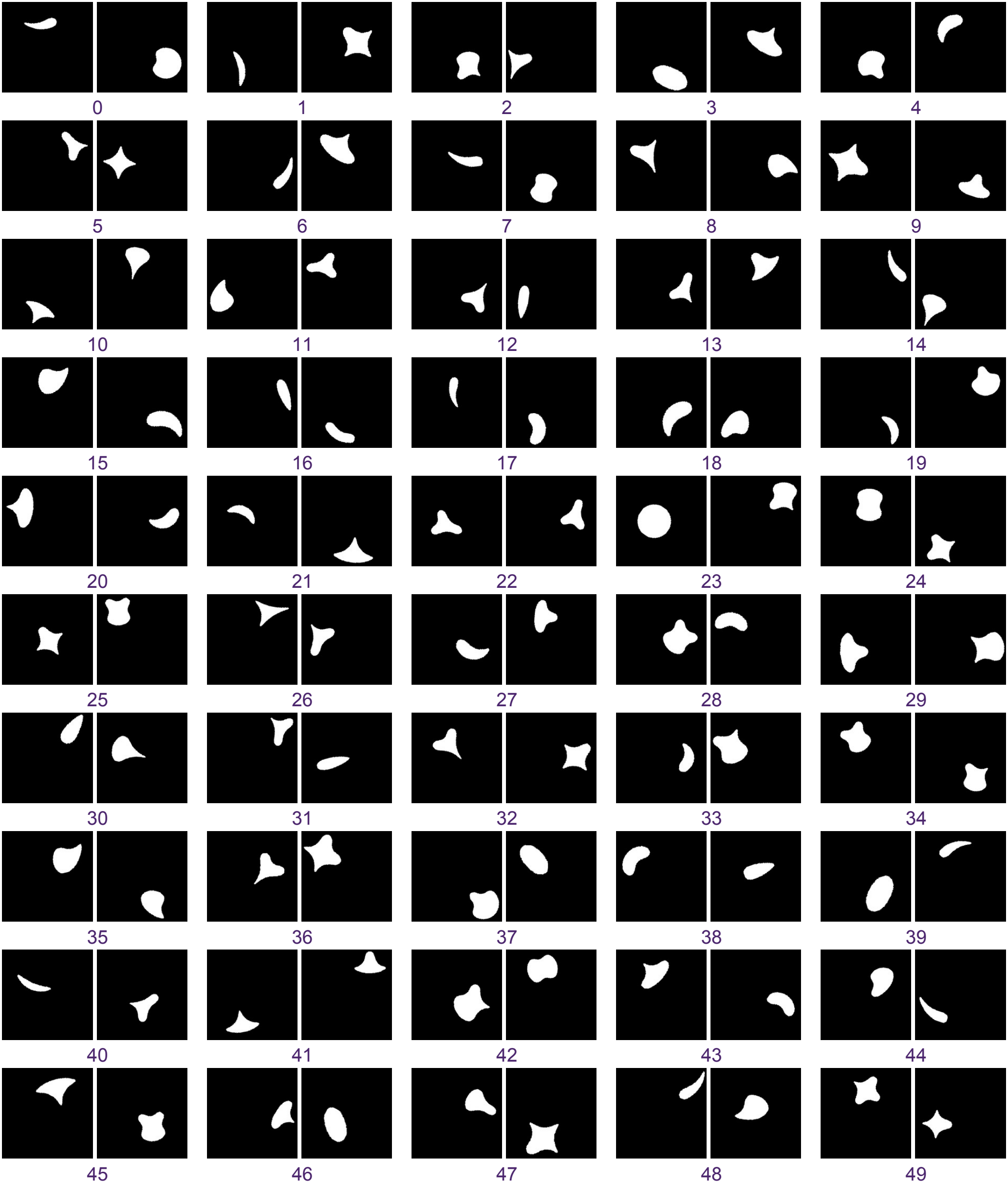
The 100 prime images used in the 50-scene experiment. Each scene ID labels a pair showing Prime A on the left and Prime B on the right, following Figure 4. Each object is shown at its original position on the 400 × 400-pixel canvas.

## C. Suppressive priming across the 50-scene dataset

**Figure C.1:**
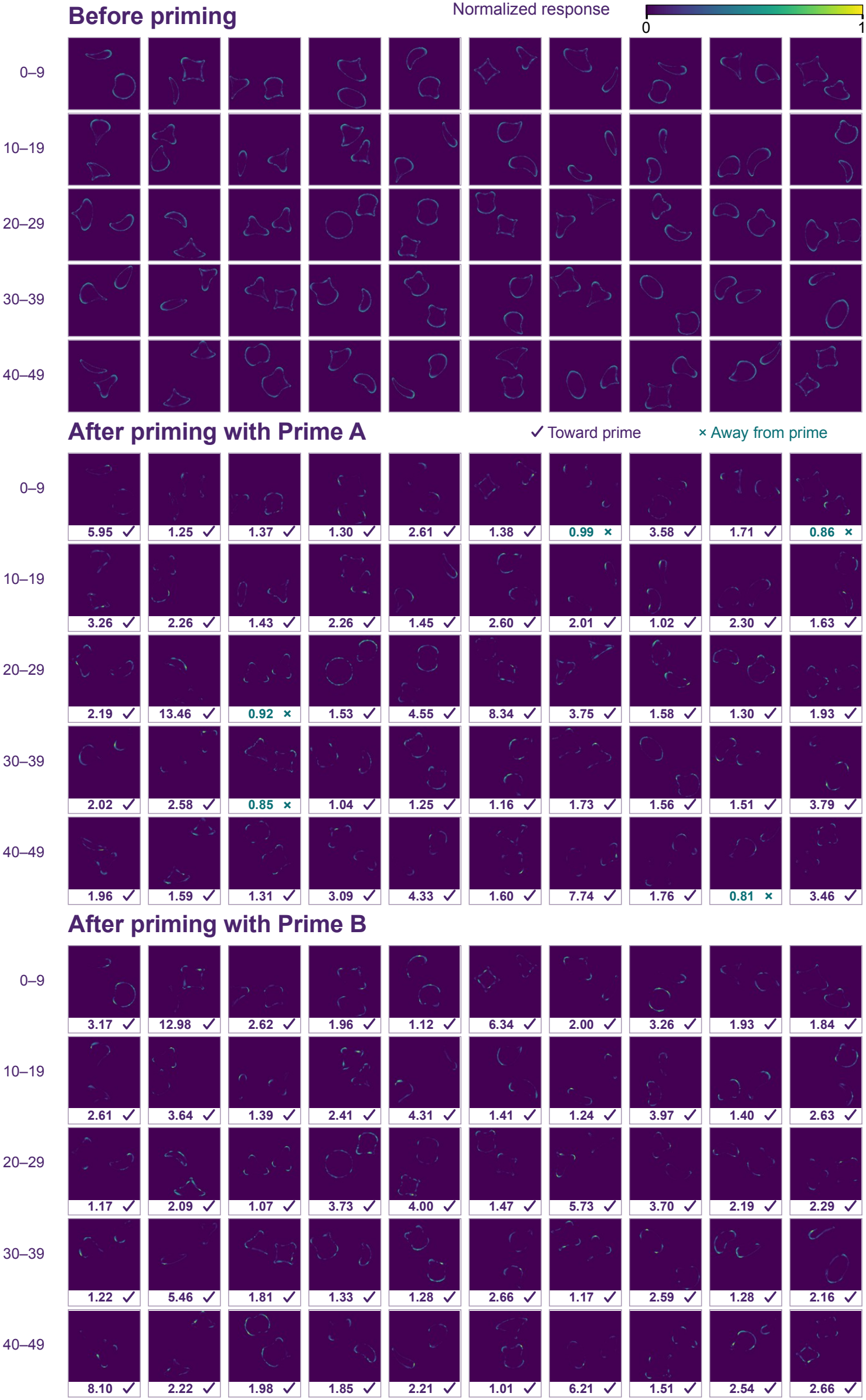
Pooled curvature responses visualization before and after suppressive priming in the scene order of Figure 4. For display, responses below the 95th percentile for each scale and curvature sign were set to zero before pooling. Each pooled map was normalized separately. The number below each primed map is *G*_*T* /*D*_ from the raw responses. Checks indicate a shift toward the prime (*G*_*T* /*D*_ >1), and crosses indicate a shift away (*G*_*T* /*D*_ < 1).

## D. Local relevance scoring functions

For a fixed layer *l* and component *i*, let *m* = (*j, k*) ∈ *K*_*l,i*_ index a feature channel and let 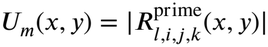 be its absolute prime response. For a quantity *z*_*m*_ defined in each channel, we normalize it within the pool as

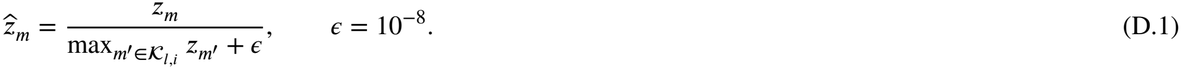

The peak activation *P*_*m*_ and total response energy *E*_*m*_ are

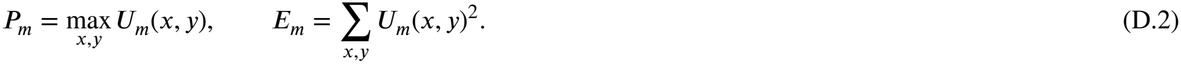

Structural coherence measures how strongly neighbouring pixels respond together. Let *W* and *H* be the map width and height.

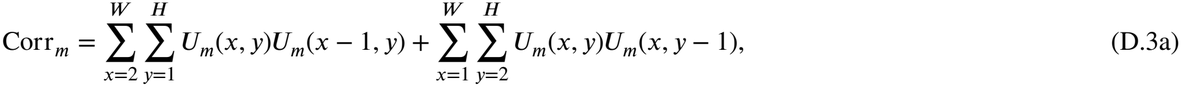

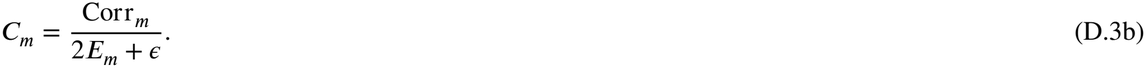

The Gini coefficient measures how concentrated the response is across pixels. Let *u*_*m*,(1)_ ≤ ⋯ ≤ *u*_*m*,(*n*)_ be the sorted values of *U*_*m*_, where *n* = *W H*. The coefficient is clipped to [0, 1].

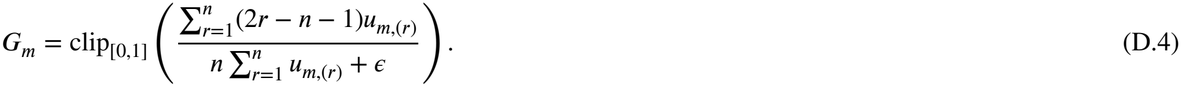

The five scoring functions use these quantities as follows.

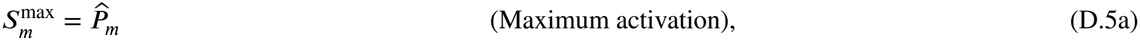

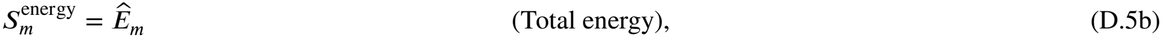

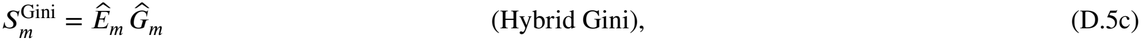

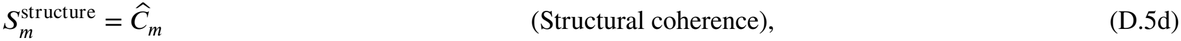

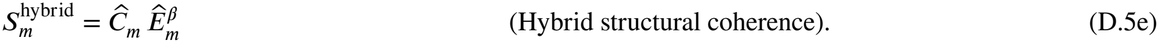

The exponent *β* can be tuned to balance the contributions of structural coherence and response energy. We used *β* = 1/4 in our experiments to reduce the influence of differences in response magnitude on the hybrid score.

## E. Regional response magnitudes and contrast gains

The background mask covers all pixels outside the target and distractor masks. Let *B* denote the summed absolute pooled curvature response within this mask. The non-target response is *N* = *D* + *B*. To calculate the target-non-target gain *G*_*T* /*N*_ and the target-background gain *G*_*T* /*B*_, we replace *D* in Eq. 8 with *D* + *B* and *B*, respectively, for both the primed and unprimed responses.

**Table E.1.**
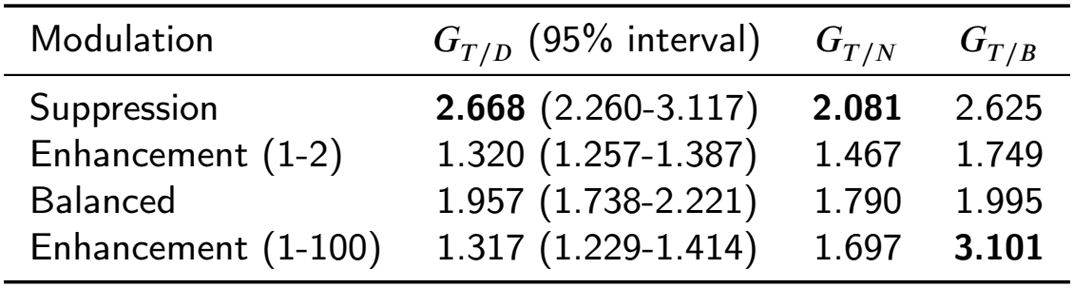
Mean contrast gains across the 50 scenes after averaging the two prime assignments within each scene. The 95% bootstrap intervals for *G*_*T* /*D*_ use 10,000 scene-level resamples.

| Modulation | *G*<sub>*T*/*D*</sub> (95% interval) | *G*<sub>*T*/*N*</sub> | *G*<sub>*T*/*B*</sub> |
|---|---|---|---|
| Suppression | **2.668** (2.260-3.117) | **2.081** | 2.625 |
| Enhancement (1-2) | 1.320 (1.257-1.387) | 1.467 | 1.749 |
| Balanced | 1.957 (1.738-2.221) | 1.790 | 1.995 |
| Enhancement (1-100) | 1.317 (1.229-1.414) | 1.697 | **3.101** |

When we included the background with the distractor, suppression still gave the largest mean gain, although the difference between suppression and matched enhancement narrowed (Table E.1 and Figure E.1). When we compared the target with the background alone, matched enhancement gave a larger mean gain than suppression (3.101 versus 2.625). Under matched enhancement, the responses to both objects increased more than the background response on average (Table E.2). This helps explain why the target stood out more against the background even though the shift in preference towards the target over the distractor was smaller.

**Table E.2.**
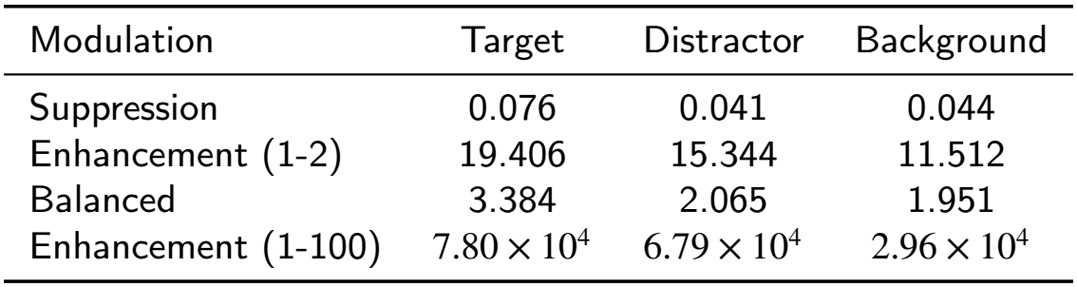
Mean primed/unprimed response ratios in each evaluation region, averaged within scenes and then across the 50 scenes. These values are model response ratios rather than calibrated firing rates.

| Modulation | Target | Distractor | Background |
|---|---|---|---|
| Suppression | 0.076 | 0.041 | 0.044 |
| Enhancement (1-2) | 19.406 | 15.344 | 11.512 |
| Balanced | 3.384 | 2.065 | 1.951 |
| Enhancement (1-100) | 7.80 × 10<sup>4</sup> | 6.79 × 10<sup>4</sup> | 2.96 × 10<sup>4</sup> |

We also examined how the choice of local relevance scoring function affected the other two contrast measures. As shown in Table E.3, hybrid structural coherence score performed better even when taking into account of the background and the non-target metrics.

**Table E.3.** Mean contrast gains at pooled curvature for five local relevance scoring functions on the first 20 scenes (first object as prime), with 95% bootstrap intervals for *G*_*T* /*D*_.

| Scoring function | *G*<sub>*T*/*D*</sub> (95% CI) | *G*<sub>*T*/*N*</sub> | *G*<sub>*T*/*B*</sub> | Scenes with *G*<sub>*T*/*D*</sub> > 1 |
|---|---|---|---|---|
| Hybrid structural coherence (default) | **2.061** (1.609-2.599) | **1.986** | **3.131** | **18/20** |
| Maximum activation | 1.208 (0.936-1.505) | 0.793 | 0.587 | 12/20 |
| Total energy | 2.020 (1.490-2.566) | 1.078 | 0.757 | 14/20 |
| Hybrid Gini | 2.053 (1.516-2.612) | 1.073 | 0.745 | 14/20 |
| Structural coherence | 1.512 (1.217-1.855) | 1.482 | 1.765 | 16/20 |

**Figure E.1:**
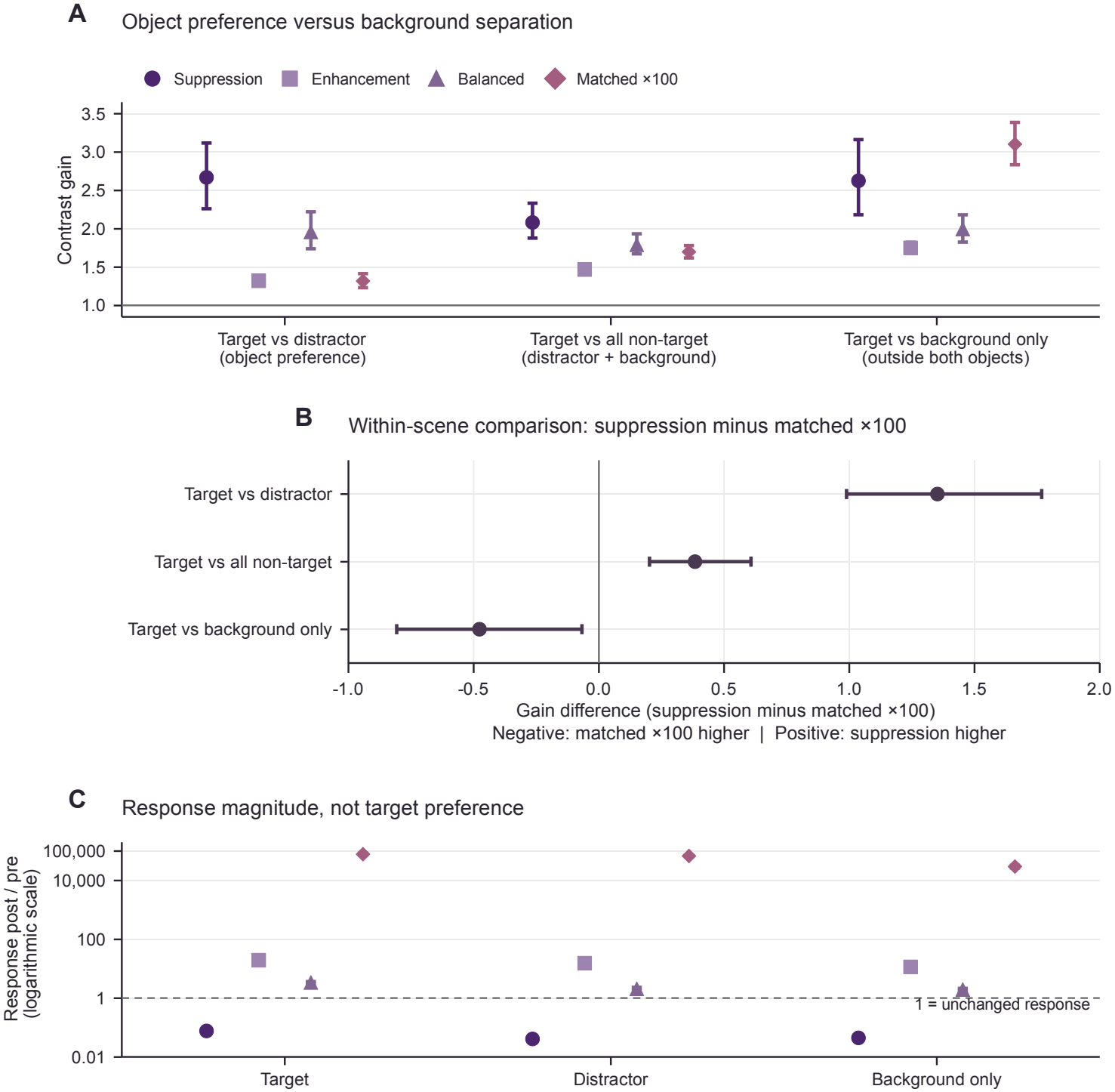
Contrast gains and regional response magnitudes, corresponding to Tables E.1 and E.2. (A) Target-distractor, target-non-target, and target-background gains, where all non-target includes distractor and background responses. (B) Within-scene paired gain differences (suppression minus enhancement (1-100)) for the three comparisons. Negative values indicate an advantage on enhancement (1-100), labelled “matched ×100” in the figure. (C) Primed/unprimed regional response ratios on a logarithmic axis. A ratio of 1 indicates an unchanged response. Means and 95% bootstrap intervals are shown across all 50 scenes.

## Notes

https://gitlab.nvision.eecs.yorku.ca/ychow/feature-based-inhibitory-priming

### Competing Interest Statement

The authors have declared no competing interest.

## References

Beuth, F., Hamker, F.H., 2015. A mechanistic cortical microcircuit of attention for amplification, normalization and suppression. Vision Research 116, 241–257. doi:10.1016/j.visres.2015.04.004.

Cave, K.R., 1999. The FeatureGate model of visual selection. Psychological Research 62, 182–194. doi:10.1007/s004260050050.

Desimone, R., Duncan, J., 1995. Neural mechanisms of selective visual attention. Annual Review of Neuroscience 18, 193–222. doi:10.1146/annurev.ne.18.030195.001205.

Hamker, F.H., 2005. The emergence of attention by population-based inference and its role in distributed processing and cognitive control of vision. Computer Vision and Image Understanding 100, 64–106. doi:10.1016/j.cviu.2004.09.005.

Hu, J., Shen, L., Sun, G., 2018. Squeeze-and-excitation networks, in: 2018 IEEE/CVF Conference on Computer Vision and Pattern Recognition (CVPR), IEEE. pp. 7132–7141. doi:10.1109/CVPR.2018.00745.

Lindsay, G.W., Miller, K.D., 2018. How biological attention mechanisms improve task performance in a large-scale visual system model. eLife 7, e38105. doi:10.7554/eLife.38105.

Mehrani, P., Tsotsos, J.K., 2021. Early recurrence enables figure border ownership. Vision Research 186, 23–33. doi:10.1016/j.visres.2021.04.009.

Mehrani, P., Tsotsos, J.K., 2023. Learning a model of shape selectivity in V4 cells reveals shape encoding mechanisms in the brain. Journal of Neuroscience 43, 4129–4143. doi:10.1523/JNEUROSCI.1467-22.2023.

Moran, J., Desimone, R., 1985. Selective attention gates visual processing in the extrastriate cortex. Science 229, 782–784. doi:10.1126/science.4023713.

Navalpakkam, V., Itti, L., 2005. Modeling the influence of task on attention. Vision Research 45, 205–231. doi:10.1016/j.visres.2004.07.042.

Pasupathy, A., Connor, C.E., 2001. Shape representation in area V4: Position-specific tuning for boundary conformation. Journal of Neurophysiology 86, 2505–2519. doi:10.1152/jn.2001.86.5.2505.

Perez, E., Strub, F., de Vries, H., Dumoulin, V., Courville, A., 2018. FiLM: Visual reasoning with a general conditioning layer. Proceedings of the AAAI Conference on Artificial Intelligence 32, 3942–3951. doi:10.1609/aaai.v32i1.11671.

Posner, M.I., 1980. Orienting of attention. Quarterly Journal of Experimental Psychology 32, 3–25. doi:10.1080/00335558008248231.

Rodríguez-Sánchez, A.J., Tsotsos, J.K., 2012. The roles of endstopped and curvature tuned computations in a hierarchical representation of 2D shape. PLOS ONE 7, e42058. doi:10.1371/journal.pone.0042058.

Rosenfeld, A., Biparva, M., Tsotsos, J.K., 2018. Priming neural networks, in: 2018 IEEE/CVF Conference on Computer Vision and Pattern Recognition Workshops (CVPRW), IEEE. pp. 2011–2020. doi:10.1109/CVPRW.2018.00270.

Torralba, A., 2003. Contextual priming for object detection. International Journal of Computer Vision 53, 169–191. doi:10.1023/A:1023052124951.

Tsotsos, J.K., 1990. Analyzing vision at the complexity level. Behavioral and Brain Sciences 13, 423–445. doi:10.1017/S0140525X00079577.

Tsotsos, J.K., 2011. A Computational Perspective on Visual Attention. MIT Press, Cambridge, MA. doi:10.7551/mitpress/9780262015417.001.0001.

Tsotsos, J.K., Culhane, S.M., Wai, W.Y.K., Lai, Y., Davis, N., Nuflo, F., 1995. Modeling visual attention via selective tuning. Artificial Intelligence 78, 507–545. doi:10.1016/0004-3702(95)00025-9.

Wolfe, J.M., 1994. Guided search 2.0: A revised model of visual search. Psychonomic Bulletin & Review 1, 202–238. doi:10.3758/BF03200774.

Woo, S., Park, J., Lee, J.Y., Kweon, I.S., 2018. CBAM: Convolutional block attention module, in: Computer Vision – ECCV 2018, Springer. pp. 3–19. doi:10.1007/978-3-030-01234-2_1.

Zou, H., Hastie, T., 2005. Regularization and variable selection via the elastic net. Journal of the Royal Statistical Society: Series B (Statistical Methodology) 67, 301–320. doi:10.1111/j.1467-9868.2005.00503.x.

